# Median-safe is not sample-safe: target- and model-specific precision allocation for co-folding

**DOI:** 10.64898/2026.12.19.775417

**Authors:** Guixing Ma, Huiling Cao

## Abstract

Quantization is usually judged by median accuracy, but in co-folding a near-BF16 median can hide specific targets adopting the wrong inter-chain register, and the responsible module changes with the model. We quantized Boltz-2 module by module across an 80-target matrix and measured structure, confidence and binding. FP8 largely matched BF16; NVFP4 preserved the median but amplified a pre-existing bad basin in 9P6J and, at 20 samples, exposed failures in 25YV/43CQ. Sensitivity was target- and model-specific: 9P6J was trunk-critical in Boltz-2 but diffusion-sensitive in Boltz-1; 25YD/9X23 were diffusion-critical, while atom-only quantization remained stable. Trunk-only NVFP4 gave 0/20 failures across 18 baseline-safe dimers versus 13/20 in 9P6J; a preregistered five-sample probe predicted outcomes 7/7. FP8 trunk with NVFP4 diffusion left 6/20 failures on 9P6J. Confidence missed the weight-only hazard (pLDDT false passes 3.4% to 9.4%); affinity ranking survived. Precision allocation must therefore be evaluated per target, module and sample; a median cannot certify assemblies.

## Introduction

Co-folding models such as AlphaFold 3, Boltz-2 and Protenix predict structure, confidence and, for Boltz-2, binding [1–3]. This multi-output design makes quantized co-folding a multi-axis problem: a precision change can leave coordinates bit-identical while shifting confidence, or preserve ranking while changing absolute affinity [4–6,13–16]. The outputs are not interchangeable: coordinates, pLDDT/ipTM/pde and affinity are separate heads with different training signals and different failure modes. A recipe that preserves one can damage another. As 4-bit co-folding becomes practical, the question is which allocation is safe.

Boltz-2 makes the allocation concrete: four quantizable modules—trunk, diffusion, confidence and affinity—so a precision policy must be specified across all four modules. The trunk builds the pair representation, diffusion samples coordinates, the confidence head produces pLDDT/ipTM/pde, and the affinity head scores compounds. A lesion can therefore be localized to a module and read out on an axis.

Protein language models and monomer folding backbones have been quantized before [6–10,26], and layer-wise FP4 sensitivity is well established in vision and language models [11,12,40]; geometric-aware or equivariant quantization offers related design directions [19,20]. Protein studies, however, usually optimize mean local accuracy and rarely include a protein–protein assembly endpoint. That omission matters because a complex requires a discrete inter-chain register: near-threshold dimers can be bistable, and local metrics can remain high while the assembly selects an alternative packing [21–25]. Protein-model quantization shows that means hide per-item failures [28]; co-folding’s hidden failure is an inter-chain register collapse, not a local-accuracy drop. Confidence selection can mislead without quantization [39,43]. A mean-lDDT benchmark can certify a locally accurate but globally wrong model; the unit is the joint target × sample distribution. What is missing is a matched module-level test that separates these outputs under one precision perturbation and an assembly endpoint that distinguishes local folding from inter-chain register.

A quantized docking framework is the closest design precedent: it keeps residual streams and geometry-sensitive operations at BF16 while quantizing 8-bit linear layers, and reports stable protein–ligand docking accuracy [38]. That result does not establish an FP4 rule for co-folding: it uses W8A8 rather than FP4, does not measure protein–protein assembly, confidence or affinity, and does not test the failure mode that matters here. A co-folding model must choose a discrete inter-chain register, and a low-bit perturbation can select the wrong basin while the local fold stays native-like [21–25].

We therefore ask four questions: which output axis is damaged by which module; whether damage is single-module or interaction; whether a mixed-precision policy can rescue an assembly without BF16; and whether confidence warns before a gate fails. We combine an 80-target precision matrix, 9P6J module/block matrices, a 5×20 affinity panel and Protenix, Boltz-1 and OpenFold3 controls. Across 18 baseline-safe dimers, trunk-only NVFP4 produced no failures (0/20), whereas 9P6J reached 13/20; in Boltz-2, 9P6J is trunk-critical, but in Boltz-1 the same target is diffusion-sensitive, and 25YD and 9X23 are diffusion-critical in Boltz-2. The resulting picture is one of multi-module, target-specific and non-monotone precision instability, with an actionable module context. We provide a matched precision-lesion audit, a module-level double dissociation and a candidate allocation: FP8 trunk + NVFP4 diffusion/affinity, not token protection. Confidence remains a separate risk axis, and a pLDDT+ipTM filter is tested only as a conservative supplement.

## Results

### A three-axis lesion map separates structure, confidence and binding

We quantized each Boltz-2 module on ten targets (Fig. 1; Supplementary source data). Confidence-only NVFP4 leaves coordinates unchanged but lowers mean pLDDT 0.9059 to 0.9024 and mean ECE 0.0094 to 0.0129; affinity-only is inert for coordinates and confidence but changes the absolute affinity scale; trunk- and diffusion-only move lDDT by +0.0018 and −0.0015. The axes are dissociable at module level (Fig. 1). The asymmetry is diagnostic: a confidence-only lesion is invisible to lDDT but changes the gate, and an affinity-only lesion is invisible to both structure and confidence but changes absolute affinity. A single-axis benchmark would rank these modules identically.

**Fig. 1.**
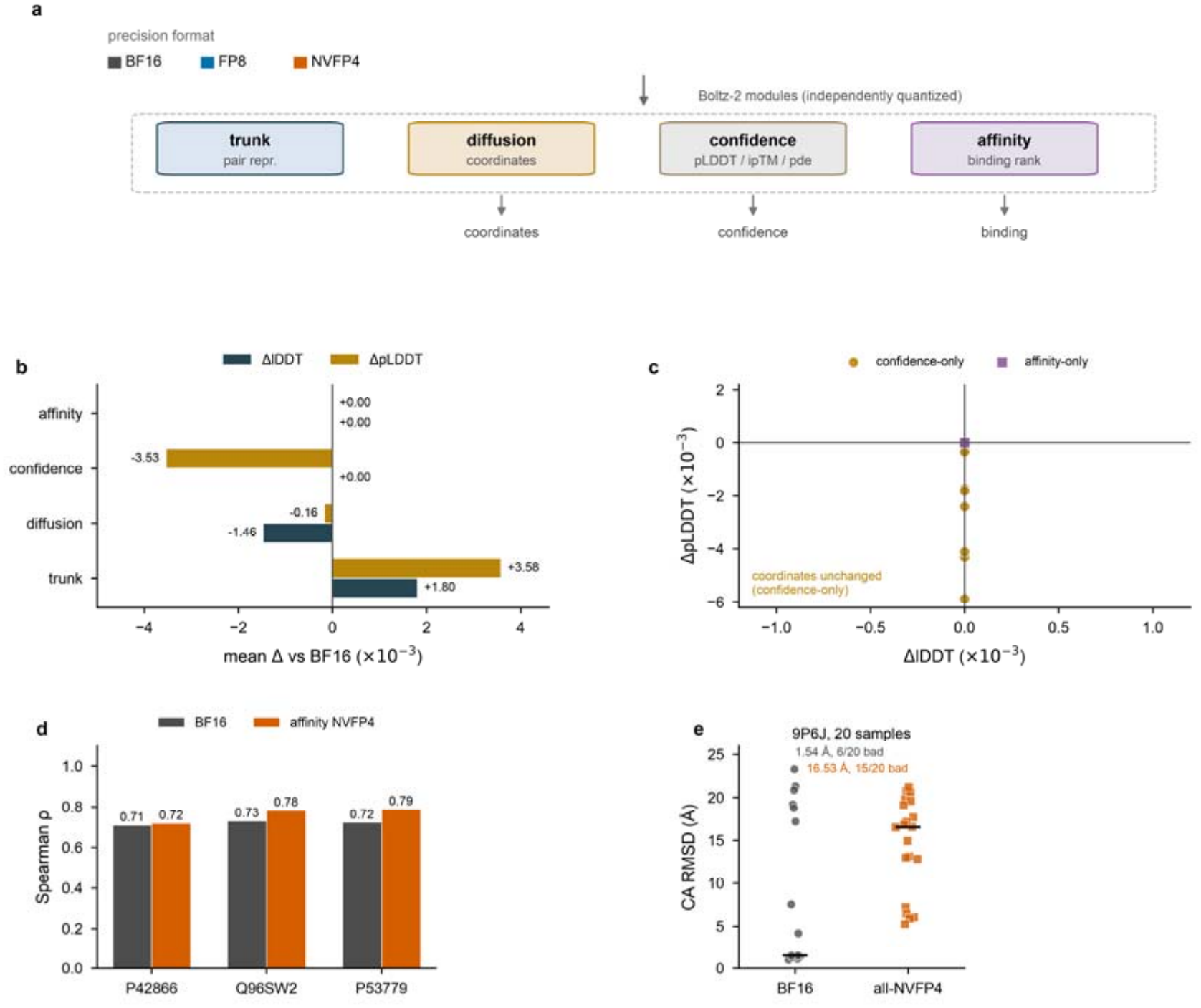
A three-axis precision map. (a) Precision formats feed four independently quantizable Boltz-2 modules; readouts are coordinates, confidence and binding. (b) Mean ΔlDDT and ΔpLDDT for trunk, diffusion, confidence and affinity on the matched ten-target lesion panel (units 10⁻³). (c) Per-target dissociation for confidence-only and affinity-only: confidence-only leaves coordinates unchanged but lowers pLDDT; affinity-only is exact for both. (d) Affinity Spearman ρ on the five-target × 20-compound panel; three strong targets and two weak controls are shown. (e) 9P6J 20-sample CA-RMSD distributions under BF16 and all-NVFP4; horizontal bars mark medians and labels give the number of samples above 10 Å.

### The NVFP4 tail is baseline-conditioned and target-specific

At the median, FP8 is close to BF16 across 80 targets (median per-target, |ΔRMSD| 0.038 Å, below the BF16 seed-to-seed null of 0.067–0.083 Å; only one target, 9Z0O, moves above +1 Å, while 9XOR is the largest negative at −2.42 Å). NVFP4 leaves the median near BF16 (+0.046 Å; absolute median 0.078 Å), but its tail is real: 8/80 above +0.5 Å, 5/80 above +1 Å and 2/80 above +3 Å. In the 15-sample-per-target 80-target table, all 65 BF16-safe targets stayed globally safe under all-module NVFP4, 13/15 BF16-bad targets stayed bad, and 74/80 had identical bad counts (r=0.988); 9P6J alone gained ≥3 bad samples (5/15 to 12/15). At 20 samples, 25YV and 43CQ expose additional all-NVFP4 failures (17/20 and 6/20 bad), so this matrix under-resolves rare assemblies. 12FC and 13AN are native-like median exceptions. The tail is dimer-enriched (7/20 versus 1/60 above +0.5 Å; Fisher OR 31.8, p=1.65×10 ; BF16-easy 3/10 versus 0/53, p=3.0×10⁻³), consistent with an inter-chain register that monomers lack [21–25]. At 1 Å, 4/20 dimers versus 1/60 monomers exceed the threshold (p=0.013); at 2 Å, 2/20 versus 0/60 (p=0.060). Within the 80-target panel, a 15-sample BF16 screen had 100% recall for global failure; external 25YD/9X23 are baseline-clean counterexamples.

Three dimers illustrate the tail and are not equivalent: 25CZ is already 18.0 Å under BF16 and moves +5.0 Å; 12FC is native-like under BF16 (1.37 Å) but moves +1.94 Å to 3.32 Å; 9P6J is the only native-like dimer with a >3 Å Δ vs BF16 (1.58 to 18.73 Å; Fig. 2d). ΔNVFP4 is not explained by chain length, MSA depth, coverage or maximum chain length (Spearman |ρ|≤0.10), so the tail is baseline-conditioned and target-specific, not a size artefact. 9P6J makes it concrete: BF16 median 1.54 Å but 6/20 samples above 10 Å; NVFP4 puts 15/20 above 10 Å and raises the >5 Å fraction from 0.35 to 1.00 (Fig. 2; Supplementary source data).

**Fig. 2.**
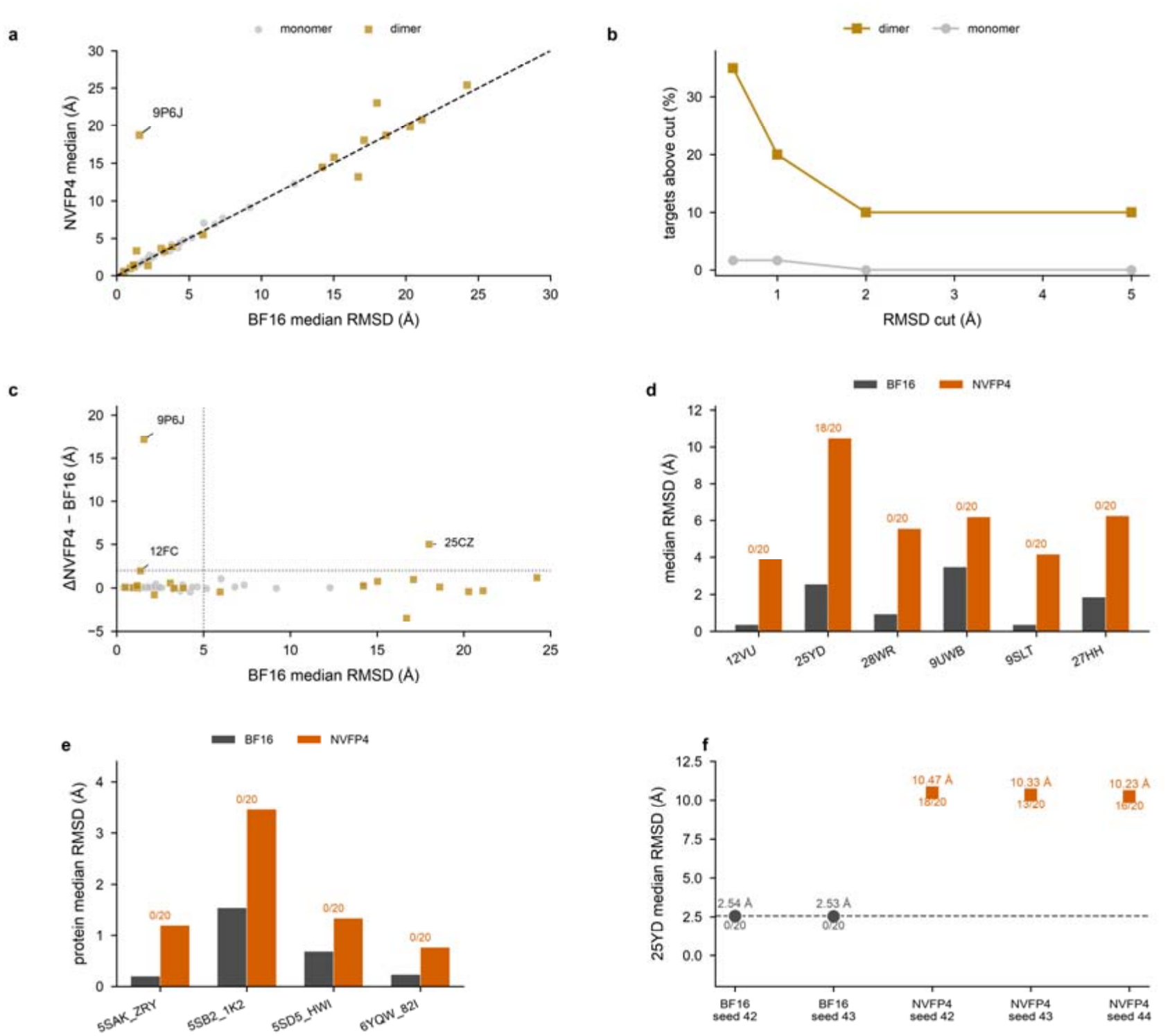
The NVFP4 tail is baseline-conditioned, target-specific and invisible to public single-chain benchmarks. (a) Per-target median RMSD under BF16 and NVFP4; 9P6J is the extreme dimer; in the 15-sample-per-target 80-target table all 65 BF16-safe targets stay safe under all-module NVFP4, while 13/15 BF16-bad targets remain bad and 74/80 counts are identical; within this panel, a 15-sample BF16 screen had 100% recall for global failure, while external 25YD/9X23 are baseline-clean counterexamples. (b) Fraction of targets above a 0.5–5 Å cut, dimers versus monomers. (c) ΔNVFP4−BF16 against the BF16 baseline; 25CZ is already 18.0 Å under BF16, 12FC shifts by +1.9 Å, and 9P6J is the native-like dimer with a >3 Å Δ. (d) Six reference-valid external dimers at 20 samples; 25YD is a second strong collapse (18/20 bad at seed 42), while the other five remain 0/20 but shift their medians to 3.9–6.2 Å. A separate four-dimer independent panel (24RK, 10OJ, 9WEP, 9X23) is listed in Table S4: the first two are 0/20 above 10 Å yet fall to median lDDT 0.45–0.51, and 9X23 is 20/20 above 10 Å. (e) Four public PoseBench single-chain complexes at 20 samples; all are 0/20 bad under both precisions, so this benchmark misses the assembly failure [47]. (f) 25YD seed replication: medians are stable at 10.23–10.47 Å, but the bad count is 13–18/20.

### Assembly instability is multi-module and context-dependent

The token-only collapse is reproducible but not unique. In a full 9P6J matrix (five samples, 200 steps), BF16 is 1.52 Å and atom-only 1.70 Å, whereas trunk-only, token-only and diffusion-only are 14.63, 18.19 and 19.28 Å; token+atom, trunk+diffusion and all-NVFP4 are 18.2–18.7 Å (Fig. 3a). A 20-sample 200-step audit resolves the apparent equivalence: trunk-only is 17.58 Å/13 bad and all-NVFP4 16.53 Å/15 bad, but diffusion-only is 5.28 Å/2 bad (lDDT 0.679); 9P6J is therefore trunk-critical, not a module-general collapse (Table S3). Atom-only is not sufficient, and a module safe alone can be unsafe in combination; rescue must protect the context.

**Fig. 3.**
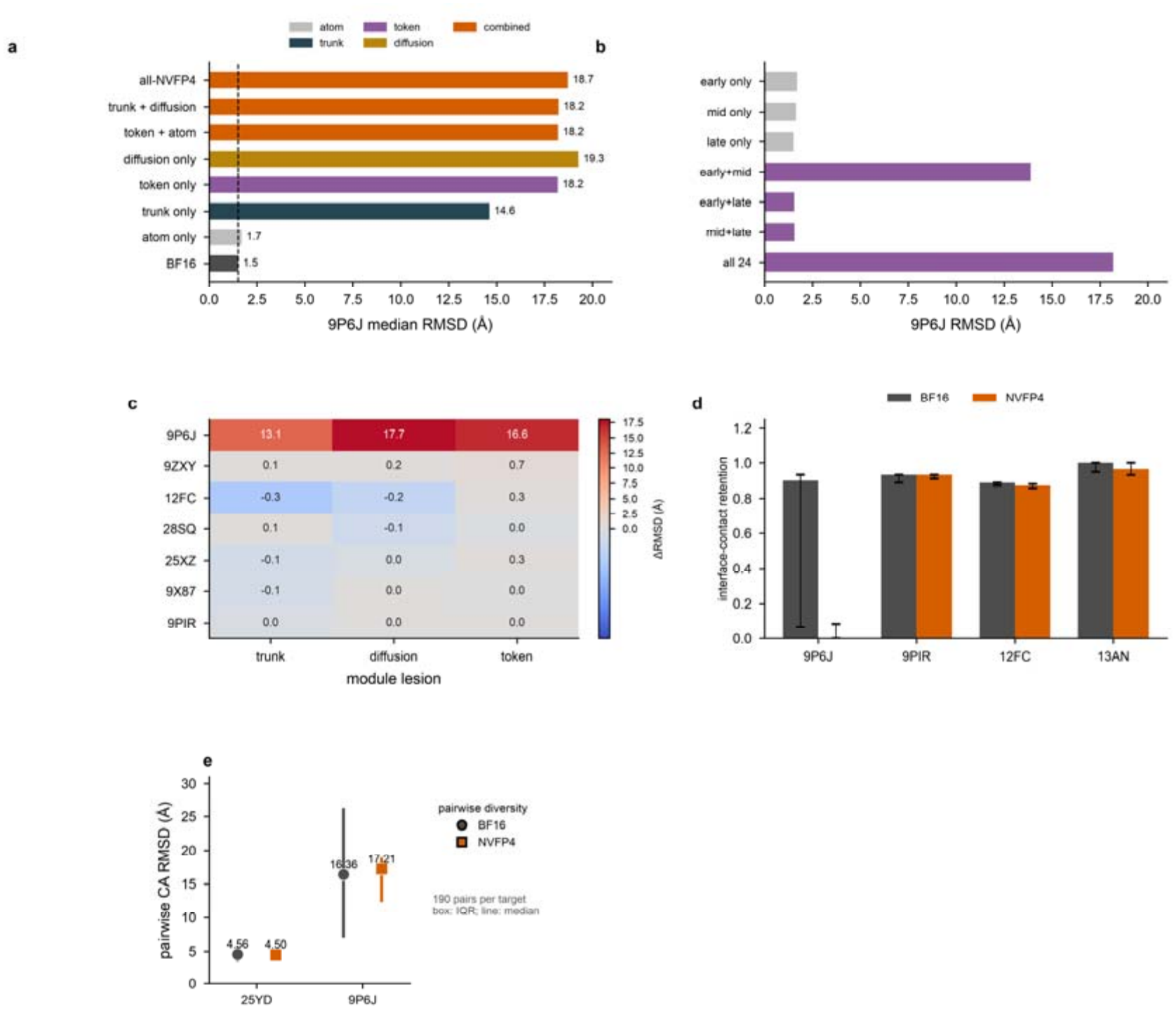
Assembly instability is multi-module, register-specific and not a diversity collapse. (a) 9P6J median RMSD for the five-sample module matrix; at five samples, trunk-only, token-only and diffusion-only can each collapse the assembly, while atom-only stays near BF16; a 20-sample 200-step audit later identifies trunk as the critical module (Fig. 4c). (b) Token block dose: single groups are safe, early+mid fails, early+late and mid+late are safe, and all 24 fail. (c) Target × module heatmap of ΔRMSD for seven dimers; 9P6J is an order of magnitude above the other six. (d) Interface-contact retention under BF16 and NVFP4; for 9P6J the reference has 35 inter-chain CA pairs (30 mapped), and retention falls from 0.90 to 0.00, while 9PIR, 12FC and 13AN stay at 0.87–0.97. (e) Pairwise CA-RMSD diversity over 190 pairs per arm; the NVFP4 ensembles do not lose diversity (25YD median 4.50 vs 4.56 Å; 9P6J 17.21 vs 16.36 Å), so the failure is basin selection, not mode collapse.

The token-block pattern is non-additive: early, mid or late blocks alone stay at 1.70/1.64/1.51 Å, early+mid fails at 13.89 Å, early+late and mid+late stay at 1.55/1.56 Å, and protecting one group does not rescue (17.1–19.5 Å). Six dimers stay within 1.3 Å of BF16; 9P6J shifts by +13.1/+17.7/+16.6 Å (Fig. 3c). The 25YD module swap gives the opposite logic: trunk-only is 3.11 Å/0 bad, while BF16 trunk + NVFP4 diffusion is 10.25 Å/14 bad, and all-NVFP4 is 10.47 Å/18 bad (Fig. 4c; Table S3). Its median is seed-stable but the bad count is 13–18/20, so it is a second sample-level collapse, not a second median collapse. 9X23 reproduces the diffusion-driven logic: trunk-only is 1.38 Å/0 bad, diffusion-only 12.85 Å/20, and all-NVFP4 12.50 Å/20. 9P6J is the mirror: trunk-only 17.58 Å/13 bad, diffusion-only 5.28 Å/2. An independent 5-sample matrix in 12FC, 9PIR and 9ZXY does not reproduce the >10 Å collapse: all-NVFP4 is 1.11, 0.52 and 2.01 Å (Δ −0.26/+0.03/+0.84 Å), and single-module medians stay ≤2.0 Å; 9ZXY has an 8.1 Å sample. Register loss is visible in contacts: 9P6J retention falls from 0.90 to 0.00 under NVFP4, while 9PIR, 12FC and 13AN remain at 0.87–0.97 (Fig. 3d).

**Fig. 4.**
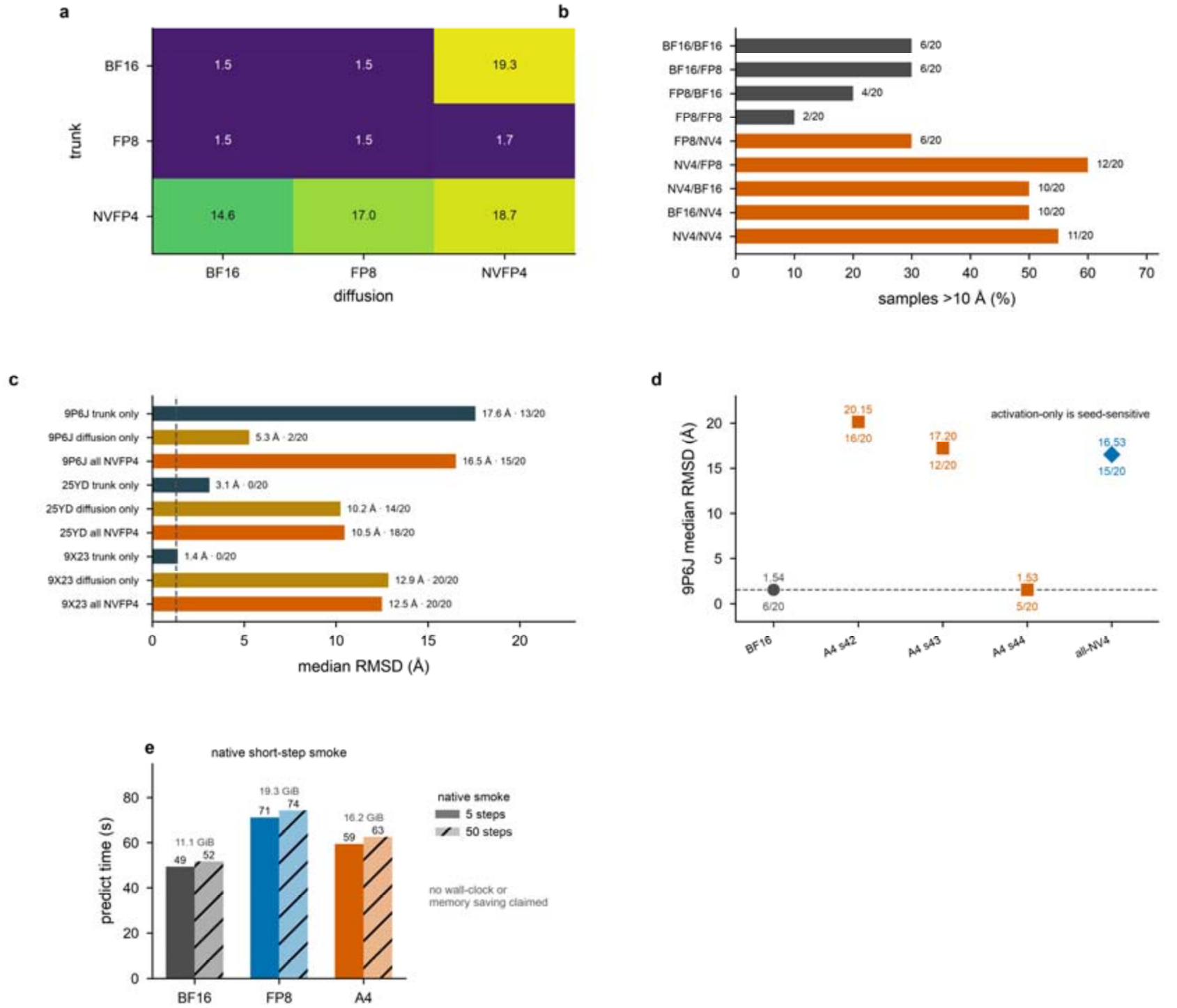
Precision context, not bit-width. (a) Five-sample 3×3 trunk × diffusion grid (grid protocol); the FP8-trunk row is median-stable, while every NVFP4-trunk cell and BF16 trunk + NVFP4 diffusion collapse. (b) The 20-sample extension of the same grid cells (grid protocol, distinct from the 200-step audit in c) shows that no tested cell is sample-safe: bad counts range from 2/20 (FP8/FP8) to 12/20 (NVFP4/FP8), and the five-sample “FP8 boundary” was a median artefact. (c) Target-specific double dissociation (20 samples, 200 steps): 9P6J is trunk-critical—trunk-only 17.58 Å/13 bad and all-NVFP4 16.53 Å/15 bad, whereas diffusion-only is 5.28 Å/2 bad—whereas 25YD and 9X23 are diffusion-critical: trunk-only 3.11 and 1.38 Å (0/20), diffusion-only 10.25 and 12.85 Å (14/20 and 20/20). (d) Activation-only a4w16 is seed-sensitive: 20.15 Å/16 bad at seed 42, 17.20 Å/12 bad at seed 43, but 1.53 Å/5 bad at seed 44, so activation precision alone is not a stable law. Gray circles, BF16; orange squares, A4/W16; blue diamond, all-NVFP4. (e) Native short-step execution is slower and uses more memory than BF16, so the accuracy recipe is not a throughput claim.

### An FP8 trunk lowers the weight-only median but does not remove the basin

The collapse is not monotone in precision allocation. On 9P6J, the five-sample BF16-trunk + NVFP4-diffusion arm is 19.28 Å, but at 20 samples/200 steps it is 5.28 Å/2 bad; five-sample FP8 trunk + NVFP4 diffusion runs were 1.73/1.68/1.88 Å at seeds 42–44, but 20 samples give 6/20 bad and a 2.53 Å median (Table S3). FP8 trunk + FP8 diffusion is 2/20 (1.55 Å), so FP8 lowers the median but does not make the target sample-safe. Conversely, trunk-NVFP4 + diffusion-FP8 is 17.33 Å median and 12/20 bad; BF16 trunk + BF16 diffusion is 6/20. The trunk format changes basin occupancy, but no tested weight-only recipe eliminates it. This does not contradict the residual-safe docking report [38]—it is a different task and format—but a W8A8 rule cannot be extrapolated to FP4 assembly.

An independent four-dimer panel (20 samples each) exposes both failure types: 24RK, 10OJ and 9WEP remain 0/20, 0/20 and 1/20 above 10 Å, but their NVFP4 medians move 0.77 to 7.33, 1.26 to 8.04 and 1.06 to 9.27 Å and median lDDT falls to 0.453, 0.512 and 0.460; 9X23 moves 1.31 to 12.50 Å with 20/20 bad and lDDT 0.499. The >10 Å cutoff misses the first two, so global and local failure must be reported separately [42]. A six-dimer external panel is also not uniform: 25YD is a second collapse at seed 42 (2.54 to 10.47 Å; 18/20 bad; 13–18/20 across seeds), while 12VU, 28WR, 9SLT, 9UWB and 27HH stay 0/20 bad but shift to 3.9–6.2 Å.

Completing the 3×3 trunk × diffusion grid on 9P6J (five samples, seed 42) locates a median boundary, but 20 samples dissolve the clean phase picture (Table S3): bad counts are 2/20 for FP8/FP8, 4/20 for FP8/BF16, 6/20 for FP8/NVFP4 and BF16/BF16, 10/20 for BF16/NVFP4 and NVFP4/BF16, 12/20 for NVFP4/FP8 and 11/20 for NVFP4/NVFP4. The trunk format shifts basin occupancy; no tested cell is sample-safe. The clean five-sample “FP8-trunk row” was a median artefact, not a boundary that removes the tail. On a single 9P6J trajectory per arm, the NVFP4 trunk departs from BF16 at step 70, whereas the FP8 trunk never sustains a 2 Å gap (Table S3).

### Confidence calibration cannot see the weight-only assembly

The confidence–accuracy gap is dimer-specific [17]. Define Δgap = ΔpLDDT − ΔlDDT from 80-target medians; dimers have mean +0.0039 (bootstrap 95% CI +0.0005 to +0.0077; 14/20 positive), monomers −0.0002 (two-sided Mann–Whitney p=0.017; one-sided p=0.0086). 9P6J makes the point at sample level: its target median Δgap is +0.024 (pLDDT 0.925 versus lDDT 0.901 at 1.58 Å), yet a BF16 sample at 19.2 Å retains pLDDT 0.931 versus lDDT 0.842 (Δgap +0.088) and passes a 0.88 pLDDT gate.

At pLDDT ≥0.88, BF16 passes 58/80 with 2 bad passers (3.4%), NVFP4 53/80 with 5 (9.4%); at sample level, a target-disjoint five-fold context score preserves 88.3% coverage at a 5% nominal budget but realizes 6.1% bad, and the 10/20% budgets realize 11.5/14.0%, so sample-level exchangeability is not a guarantee (Fig. 5e; Table S7). Mean ECE (0.0232 versus 0.0224) looks reassuring while the gate admits more than twice as many bad assemblies [28]. A post-hoc isotonic map [17] fitted on BF16 dimers reduced Brier from 0.35/0.37 to 0.13/0.19, yet still gave 9P6J 0.51 success probability while 12/15 samples exceeded 10 Å; calibration cannot recover an unseen assembly error. We report a precision–safety frontier (Fig. 5b), not a single ECE. A leave-one-out logistic gate reaches AUC 0.671 with pLDDT and 0.626–0.631 with pTM; a prospective target/seed holdout is no better (pLDDT AUC 0.749, false-pass 10.3% at 29/40 coverage; logistic 0.743, 17.2% at matched coverage; Fig. 5c). pLDDT is local and flexibility-sensitive [23,24]; an assembly-aware confidence objective is missing.

**Fig. 5.**
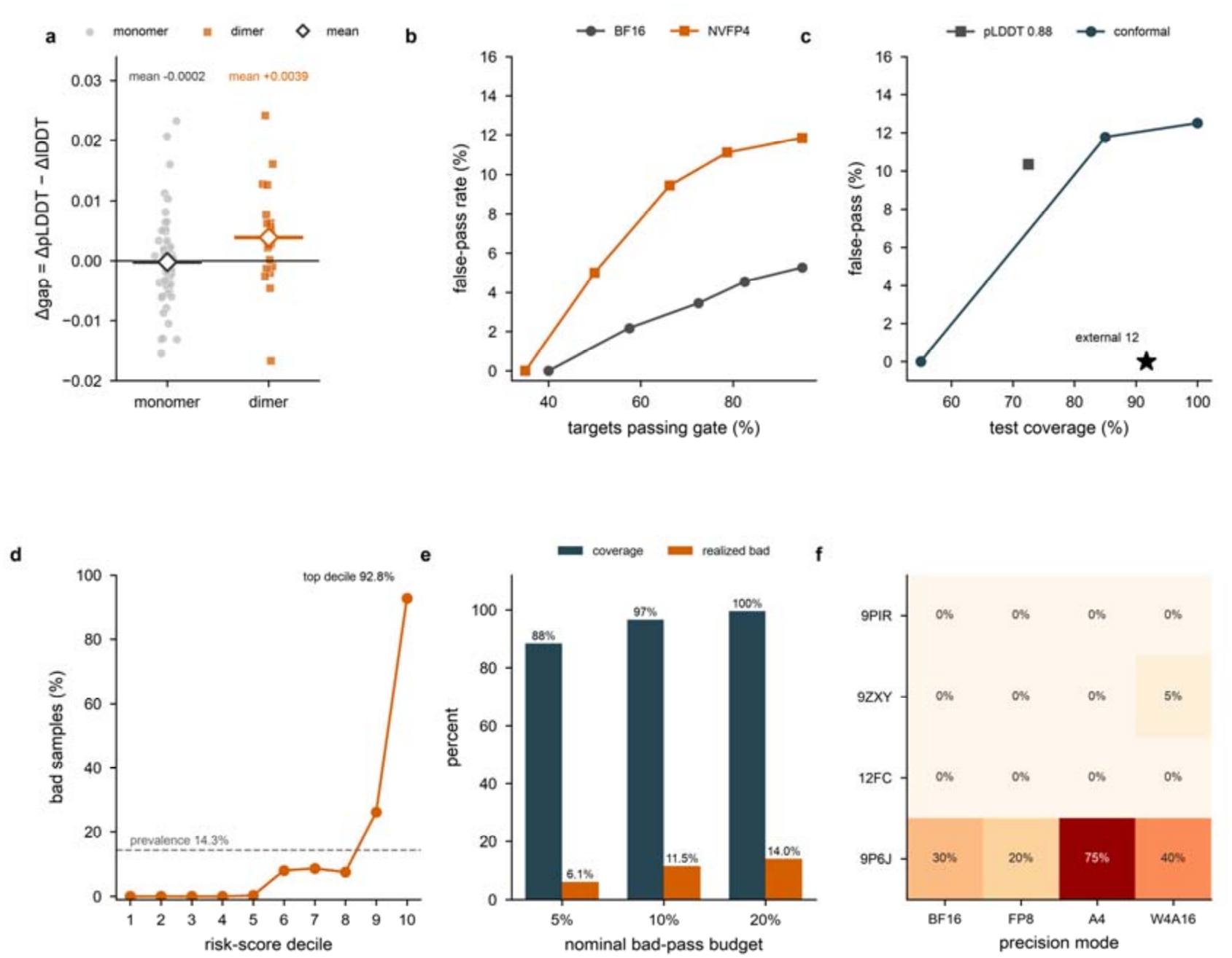
Confidence is local; sample-level risk control is not a guarantee. (a) Δgap = ΔpLDDT − ΔlDDT for dimers and monomers; the dimer distribution is shifted positive. Diamonds and horizontal lines mark group means (20 dimers, 60 monomers). (b) Precision safety frontier: false-pass rate versus target coverage for BF16 and NVFP4 at pLDDT thresholds. (c) Target-level split conformal: coverage is traded for risk control; the external 12-dimer lDDT check is marked. (d) Bad-basin fraction by decile of the per-sample context risk score; the top decile is 92.8% bad against 14.3% prevalence. (e) Sample-level risk control does not meet its nominal budget: the context score preserves 88.3/96.6/99.6% coverage but realizes 6.1/11.5/14.0% bad at nominal 5/10/20%, so the target-level gate remains the valid artifact. (f) Native precision card: 9P6J W4A16 is 40% bad despite a 2.44 Å median, and 9ZXY retains 1/20 >10 Å.

Split-conformal risk control changes the trade-off, not the information. With target-disjoint calibration (40 targets × seeds 42–43) and a 40-target seed-44 test, a 5% budget selects pLDDT 0.91: 55.0% coverage, 0/22 bad passers, versus fixed 0.88 at 72.5% coverage and 3/29 bad (10.3%); a 10% budget reaches 85.0% coverage but 4/34 bad (11.8%) (Fig. 5c). The guarantee costs coverage; it is not free improvement.

Public single-chain benchmarks miss the assembly failure: four PoseBench complexes are 0/20 bad at both precisions, though NVFP4 raises the median by 0.5–2 Å (Fig. 2e); FoldBench interfaces [25] independently show 17.2% DockQ-fail/lDDT-high rows (Table S4). A curated 12-dimer external cohort (120 samples; five BF16 and five NVFP4 per target) preserves the operating point: 0.88 passes 110/120 with zero lDDT false passes; 0.91 passes 105/120 (87.5%) with zero lDDT false passes but one global-RMSD >10 Å sample; 0.80 passes 120/120 with 10 global-RMSD >10 Å (8.3%).

Sample-level basin occupancy gives a second caution: late-token BF16 has median 1.51 Å but 1/5 samples above 10 Å; FP8 structure+affinity 1/5; early+late and mid+late 1/5; early+mid 3/5; trunk-only and diffusion-only 3/5 and 4/5 (Fig. 4c).

Finally, pLDDT is local in a stronger sense. In an independent four-dimer panel (20 samples each), NVFP4 failed all four structurally: 24RK, 10OJ and 9WEP fell to median lDDT 0.453–0.512 at 0–1/20 above 10 Å, and 9X23 reached 12.50 Å with 20/20 bad; their pLDDT was 0.58–0.63. A pLDDT ≥0.88 gate therefore rejects all 80 NVFP4 samples and has zero coverage on this panel. It is a conservative filter, not a universal safety gate; ipTM is strong but construct-sensitive [22,37] (Supplementary Table S7; Supplementary Fig. S1).

### Binding ranking survives structural quantization

Affinity-only NVFP4 preserves ranking on the three strong targets, and a 3-target × 3-seed 20-compound replication stays positive: P42866 0.709 to 0.719, Q96SW2 0.729 to 0.782, P53779 0.722 to 0.788. The panel adds weak controls P14416 0.262 to 0.380 and O14842 0.214 to 0.114 [44,45]; mean ρ 0.527 to 0.557, MAE 0.875 to 0.823. Four of five are positive; O14842 is a null-signal control and P14416 has a weak baseline (Fig. 6a). A separate 360-run replication (three strong targets × three seeds) gives mean ρ 0.577/0.586/0.603 for BF16 and 0.587/0.618/0.638 for NVFP4, with seed-level values 0.60–0.79; Q96SW2 remains the weakest target but is numerically better under NVFP4 at all three seeds (Fig. 6b). Ranking and calibration diverge: ranking is preserved at seed 42, but a five-compound seed check is variable (P53779 ρ=0.4 at seed 43); absolute pIC50 shifts, and weak controls prevent a five-target equivalence. NVFP4 affinity is suitable for ranking-only screening; absolute pIC50 should be recalibrated or kept at BF16.

**Fig. 6.**
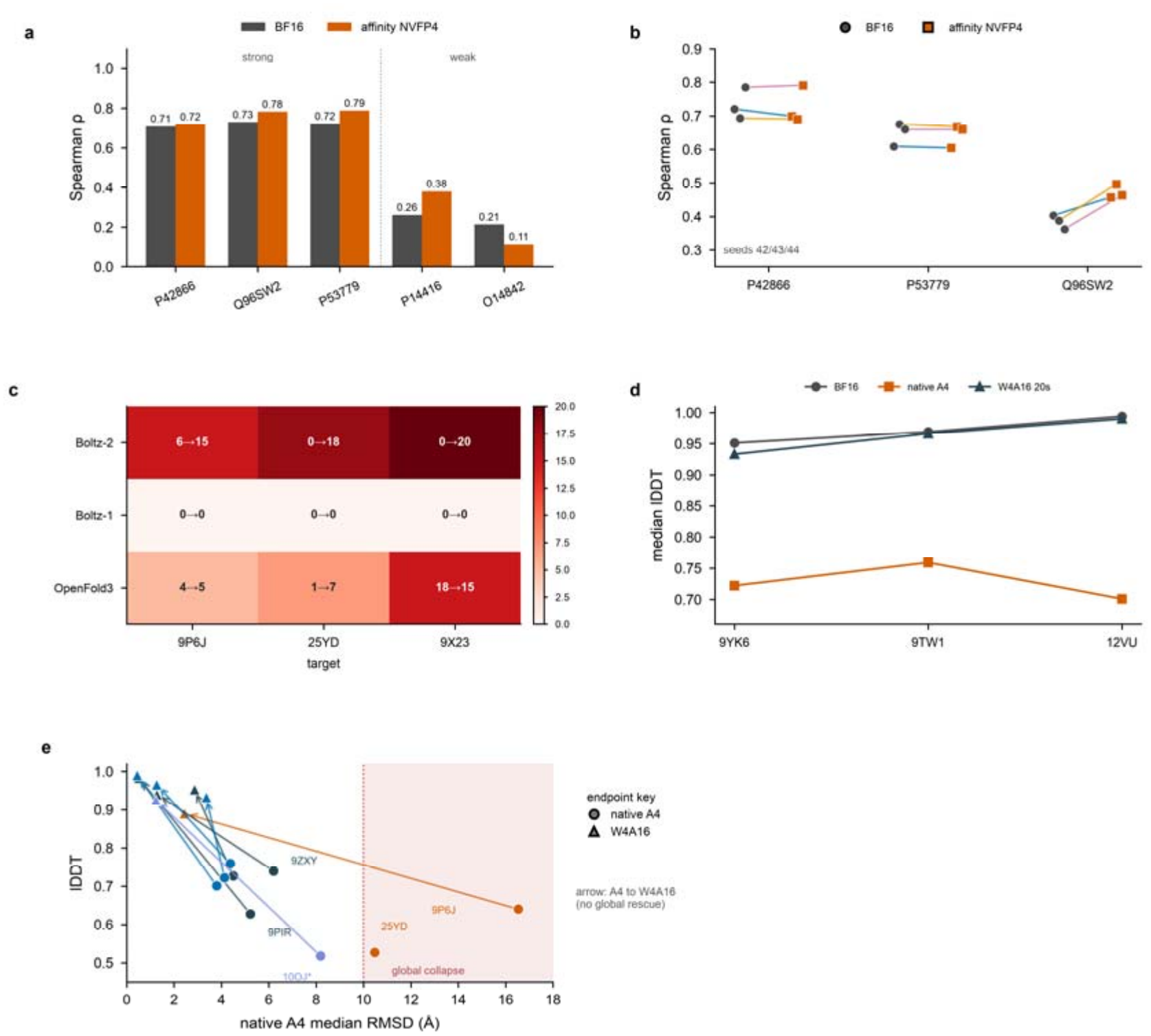
Binding ranking survives; layer collapse does not generalize. (a) Five-target × 20-compound affinity panel at seed 42; the three strong targets and two weak controls are shown separately. (b) Three strong targets × 20 compounds × three seeds; BF16 and affinity-only NVFP4 are paired by seed. Ranking is preserved (mean ρ 0.577/0.586/0.603 vs 0.587/0.618/0.638) and Q96SW2, the weakest target, is numerically better under NVFP4. (c) Model × target amplification heatmap: cells show BF16 to quantized bad samples (worst quantized arm; n=20); Boltz-1 is 0 to 0 on all three targets, Boltz-2 is 6 to 15 on 9P6J, 0 to 18 on 25YD and 0 to 20 on 9X23, and OpenFold3 is 4 to 5, 1 to 7 and 18 to 15; amplification is a model × target interaction. Boltz-1 diffusion-only a4 on 9P6J is a local 4.69 Å/lDDT 0.68 lesion that remains below the >10 Å heatmap threshold. (d) Held-out panel: native A4 (5 samples) and W4A16 (20 samples) median lDDT for 9YK6, 9TW1 and 12VU; all three are A4 local lesions, W4A16 restores lDDT, and the 9ZXY W4A16 arm still has 1/20 >10 Å, so rescue is not zero-risk. (e) Failure-mode map: native A4 median RMSD versus lDDT. 9P6J and 25YD are the two >10 Å global basins; 12FC, 9PIR, 9ZXY, 9YK6, 9TW1 and 12VU are local lesions. Circles are A4; triangles are W4A16.

### Cross-model replication is axis-specific

Protenix’s one-sample low-baseline screen (BF16 lDDT 0.373; not the competent audit) showed ΔlDDT trunk −0.0009, diffusion −0.0404, confidence +0.0001 and all −0.0405; confidence-only shifted pLDDT 90.05 to 89.59 while coordinates stayed at noise. The competent 20-sample audit was flat (0.80–0.82 Å; all arms 0/20; diffusion ΔlDDT −0.0034) and confidence-only lowered pLDDT 91.05 to 90.65, so the apparent one-sample diffusion drop is a baseline artefact.

Layer-wise collapse does not replicate. With a weak 10-step baseline (5.30 Å), token- and atom-only are 5.23/5.76 Å; with a competent 200-step baseline (0.797 Å), token- and atom-only are 0.802/0.829 Å. A mechanism test needs a competent baseline, not a 5 Å one. Boltz-1 [33] at 20 samples is a weight-level negative within the same code family (1.23/1.26/1.30 Å; 0/20 in all three arms; not an independent implementation), and its protocol-matched trunk arms are also flat (1.09 Å weight-only; 0.998 Å nvfp4a4; 0/20), and a second-target 25YV trunk-only a4 run is 2.091 Å/0/20, while its diffusion-only a4 is 4.69 Å/lDDT 0.68 (0/20 >10 Å), so the sensitive module is model-specific; official AlphaFold 3 (1.24 Å BF16; no module scopes exposed) is a baseline. OpenFold3-preview 0.4.0 [36] is not a clean negative control at 20 samples: BF16 median 1.56 Å but 4/20 >10 Å, token 5/20, atom 3/20 (max 22–23 Å); its first five samples were clean, and chain-permutation-aware rescoring leaves the counts unchanged. AF2 multimer [34,35] reaches a median of 1.52 Å / lDDT 0.916 across five models (range 1.32–1.71 Å; median pLDDT 87.6, pTM 0.77, ipTM 0.68; three recycles, MSA server) but has no quantized arm and is not a layer control (Supplementary Fig. S2). The token-specific collapse does not generalize across models; a sample-level assembly tail does. On 25YD, Boltz-1 stays 0/20 in all three arms, whereas OpenFold3 rises from 1/20 (BF16) to 7/20 (token).

A 100-target, 500-step confidence-only QAT run saturated pLDDT at 0.990 on all 20 held-out targets while lDDT stayed 0.9251 and ECE rose to 0.0577 (BF16 0.0094); a four-target/40-step panel did not predict this. Structural and contact-loss QAT also failed to rescue 9P6J (17.8–18.2 Å; Supplementary Fig. S3), so QAT is a negative control for this selective inter-chain register loss.

## Discussion

The output axes are dissociable. Assembly instability is multi-module and context-dependent, the response to precision is non-monotone, and weight-only confidence does not warn before a gate fails. Which module is critical is target- and model-specific: in 9P6J, trunk-only NVFP4 is critical in Boltz-2 but diffusion-sensitive in Boltz-1 [48], whereas 25YD and 9X23 are diffusion-critical. Contact retention distinguishes the contact-loss mode of 9P6J (0.00) from the register failure of 25YV/43CQ (0.53/0.68); retention alone does not separate safe from unsafe. This explains why “protect the token” arms fail and why FP8 can lower the median without making a target sample-safe: an allocator that ranks modules by average [11,12] or function-space [40] error can choose a numerically more accurate allocation that still lands in the wrong basin. Bit-width alone is under-specified; the same nominal format can be safe in one module context and unsafe in another. Trunk-only NVFP4 is 0/20 on 18 baseline-safe dimers but 13/20 on 9P6J, and a preregistered held-out set agrees (7/7).

Residual-safe quantization is a sensible default: keep residual streams and geometry-sensitive operations at BF16, quantize the compute-heavy linear layers [38]. Our matrix shows why that default is incomplete for FP4 co-folding. At five samples, BF16 trunk + NVFP4 diffusion is 19.28 Å, whereas FP8 trunk + NVFP4 diffusion is 1.73 Å; at 20 samples the latter is 2.53 Å but still 6/20 bad. The contrast does not contradict the docking result—that study uses W8A8 and a ligand endpoint—but it establishes a boundary: a residual-safe allocation validated at 8-bit does not automatically transfer to 4-bit assembly. Precision must be evaluated as a context; protecting the residual path is not sufficient when the diffusion branch changes the basin. The global failure is a basin-selection error, not local unfolding. In 9P6J, the bad basin keeps lDDT 0.83–0.84 and interface-local lDDT 0.905 versus 0.908 in the good basin; mean ipTM is 0.67 versus 0.36 (15-sample occupancy), a partial separator that inverts on another target. This is the co-folding analogue of an alternative-state problem [31,41] and another case where a benchmark mean hides the failure that matters [28]. Low-bit perturbations can therefore probe near-threshold bistability: if several unrelated lesions select the same alternative packing, the target is a candidate for ensemble modelling rather than single-structure deployment.

Under weight-only, pLDDT is not a risk-controlling gate. At 0.88, BF16 passes 72.5% of targets with a 3.4% lDDT false-pass rate and NVFP4 passes 66.3% with 9.4%; a logistic gate is worse at matched coverage. Conformal risk control and selective classification provide the right protocol [29,30], and protein-search work has brought conformal guarantees to functional annotation [30,32]. The co-folding version is harder because the label is an assembly error and calibration must be target-disjoint. A split-conformal gate reaches 55% test coverage with zero bad passers at a 5% budget (Fig. 5c); the external 12-dimer pilot keeps zero lDDT false passes at 87.5–91.7% coverage, with one global-RMSD outlier at 87.5%. pLDDT is local: on an independent four-dimer panel all 80 NVFP4 samples are rejected, so the gate has zero coverage and is a conservative filter, not a selector; ipTM is construct-sensitive [22,37].

The token-block pattern is non-additive; no tested weight-only recipe is sample-safe on 9P6J. The least-bad 20-sample cell is FP8/FP8 (2/20, 1.55 Å); the candidate FP8-trunk + NVFP4-diffusion cell is 1.68–1.88 Å across five-sample seeds but 6/20 bad. It is a median-context allocation, not a repair. NVFP4 affinity is suitable for ranking-only screening; absolute pIC50 should be recalibrated or kept at BF16. Next: external replication; 7/7 is not a release gate.

The controls define the boundary. Model support is sample-sensitive: Protenix is flat at 20 samples; Boltz-1 is trunk-only flat, while its diffusion-only a4 is locally degraded (4.69 Å/lDDT 0.68; 0/20 >10 Å); OpenFold3 is not flat on 9P6J (3–5/20 bad). Global risk is largely inherited at 15 samples, but 20-sample all-NVFP4 creates new global failures in 25YV/43CQ; local interface risk can also be created by quantization. QAT and interface-contact controls are negative. For deployment, a confident, well-folded but wrong register that passes a gate is costlier than a rejected good model; structural confidence is also a poor selection filter for protein function [39].

### Limitations of the study Limitations of the study

9P6J is a post hoc target, selected after the 80-target tail; the 20-sample grid covers nine arms, while layer/block arms remain five-sample; the external dimer tail and the 12-dimer/24-complex cohorts are small; the affinity panel has three strong and two weak targets; the ten-target Protenix lesion is single-sample; the best 20-sample cell (FP8/FP8) retains 2/20 bad; 25YD is a second collapse (18/20, 13–18 across seeds); QAT and random-weight nulls are negative; the two-axis gate costs coverage; and native FP4/FP8 are benchmarked in isolation, not as production throughput (Supplementary Fig. S8; Table S2).

## Methods

### Models and baseline

Boltz-2 predictions used the official checkpoint with 3 recycling steps, 200 diffusion steps and 5 diffusion samples unless stated. Protenix used the released AF3-style model; the competent baseline used 3 cycles, 200 diffusion steps and 5 samples. OpenFold3-preview used its released 155k checkpoint, a precomputed 9P6J A3M, 20 diffusion samples, seed 2746317213 and the same NVFP4 weight-only wrapper applied to the diffusion-transformer (token) or atom-attention (atom) linear layers; layers with in_features not divisible by 16 were left native; chain-permutation-aware rescoring is reported separately. All comparisons are within-model; Protenix and OpenFold3 absolute lDDT is not compared with Boltz-2.

### Targets and MSAs

The 80-target matrix contains 60 monomers and 20 dimers with precomputed MSAs. The ten-target lesion panel spans monomers and small complexes. The 9P6J, 12FC and 25XZ controls were run from data/v2/inputs_main80; 9P6J and 9PIR Protenix inputs came from data/protenix/inputs_lesion10, and 13AN/25XZ from data/protenix/hetero_inputs. Affinity targets used ChEMBL data and precomputed Boltz YAMLs.

### Weight-only quantization

Boltz-2 used --quant-recipe with module scopes trunk, diffusion, confidence, affinity, and layer scopes diffusion_token (24 transformer blocks) and diffusion_atom (atom encoder/decoder). NVFP4 and FP8 are weight-only simulated formats followed by BF16 F.linear; activations remain BF16, no fused low-bit kernel is used, and the experiments isolate numerical weight fidelity rather than throughput. Prior protein-quantization work established PTQ for protein language models [6] and activation quantization for long structure inputs [7]; here activations remain BF16 so the experiments isolate weight fidelity rather than throughput. Every run was checked for [quant] replaced=N; affinity-only NVFP4 must show 312 layers. The Protenix package was patched to add diffusion_token (diffusion_module.diffusion_transformer + linear_no_bias_s, 361 layers, 198.5 M parameters) and diffusion_atom (atom_attention_encoder + atom_attention_decoder, 112 layers, 2.12 M parameters).

### Native kernel benchmark

Native FP8 E4M3 (per-row scales) and NVFP4 (E2M1 data with E4M3 block scales, block size 16) GEMMs were timed separately from the accuracy runs on the same GB10 GPU (PyTorch 2.11, CUDA 13). We used the native torch._scaled_mm path with pre-quantized weights and activations, 10 warm-up and 20 timed iterations, and 13 shapes extracted from the Boltz-2 checkpoint: token-scale M=640, pair-scale M=65,536, atom-scale M=4,096, and 4096³/8192³ squares. Activation quantization was timed outside the GEMM; outputs were checked against the BF16 F.linear reference. These are kernel-only measurements, not a production model-throughput or measured-peak-memory benchmark; the accuracy experiments remain weight-only simulations. In a separate 9P6J smoke test (five diffusion steps, one sample, --no_kernels), replacing 2,884 linear layers gave BF16 49.3 s / 11.1 GiB, FP8 71.2 s / 19.3 GiB and native NVFP4 with fused activation quantization 59.5 s / 16.2 GiB (tables/table71_native_end_to_end.csv); this short-step check does not establish a production speed or memory advantage.

### Native 200-step and selective-activation controls

The 200-step native controls used the same Boltz-2 checkpoint with three recycling steps, 200 diffusion steps, five samples and seed 42, with selected arms extended to 20 samples; triangular kernels were disabled while native quantized linear kernels remained active. The all-BF16, all-FP8 and all-A4 arms replaced 2,884 linear layers. The paper recipe arm used an FP8 trunk with native NVFP4 diffusion. The W4A16 arm kept the token transformer, atom encoder/decoder and single conditioner in the native NVFP4-packed weight layout but ran BF16 activations through F.linear; other diffusion layers remained native A4 and the trunk remained FP8. rot used the BOLTZ_A4_ROT=1 Hadamard path, and w4a8 used the software FP4-weight/FP8-activation path. These are five-sample controls, not production timing or an 80-target accuracy arm.

### Module matrix and block dose

The 9P6J module matrix used BF16, atom-only, trunk-only, token-only, diffusion-only, token+atom, trunk+diffusion and all-NVFP4, each with five samples at 200 steps. The independent replication repeated the same eight arms on 12FC, 9PIR and 9ZXY at seed 42, five samples and 200 steps; all-NVFP4 used all four module scopes, and single-module arms used the corresponding scope. Block scopes split the 24 token blocks into early (0–7), mid (8–15) and late (16–23); the dose test quantized early+mid, early+late and mid+late (16/24) and compared them with the 8-block and 24-block arms.

Protection arms held one module or block group at BF16/FP8 while the rest were NVFP4. The FP8-trunk candidate was repeated at seeds 42, 43 and 44 on 9P6J, and at seed 42 on six additional dimers (9PIR, 28SQ, 9ZXY, 9X87, 12FC and 25XZ). The 3×3 grid independently varied trunk and diffusion among BF16, FP8 and NVFP4, with confidence and affinity at BF16, five samples, 200 steps and seed 42.

### Structure and confidence metrics

CA lDDT was computed after NW alignment with identity ≥0.9 and coverage ≥0.85; whole-complex RMSD was computed after Kabsch superposition on matched chains. DockQ [27] was computed for the 9P6J trunk, diffusion and all-structural arms (tables/table192_dockq_9p6j_modules.csv); lDDT and RMSD remain the primary metrics for consistency across the 80-target tables. Confidence metrics were pLDDT, pTM, ipTM and pde; ECE was computed at the target or residue level as stated. Interface-local lDDT is actual lDDT over reference-interface residues, not a confidence score. External complex benchmarks such as PSBench [49] are used for context, not as a precision arm. The gate frontier uses pLDDT thresholds from 0.80 to 0.92 and counts passers with lDDT ≤0.85 as false passes. For the baseline-conditioned tail analysis, native-like denotes a BF16 median RMSD ≤5 Å and tail denotes ΔNVFP4 ≥2 Å; the 10 Å threshold is used for sample-level bad basins. Interface contacts were counted over reference-interface residue pairs; the canonical 9P6J reference has 35 inter-chain CA pairs, 30 of which map to the predicted chains, and retention is the fraction present within 5 Å in the prediction.

### Affinity screens and statistics

Affinity predictions used 50 diffusion steps, 1 sample, 50 affinity steps and 1 affinity sample, seed 42. affinity_pred_value is log10(IC50), so predicted pIC50 = 6 − value; Spearman ρ was computed against median pChEMBL, MAE in pIC50 units. The five-target panel used 20 compounds per target; the three strong targets and two weak controls are reported separately. Bootstrap confidence intervals used 5,000 compound resamples; group comparisons used Fisher exact tests or Mann–Whitney tests as appropriate.

### Confidence holdout gate

The target/seed holdout split used alternating targets (40 discovery, 40 validation) and seed 44 for validation. A logistic regression on pLDDT and pTM was trained on seeds 42–43 discovery targets and evaluated at a threshold matched to the pLDDT pass count; false-pass rate is bad passers divided by passers.

### Baseline-first screen

For deployment, we recommend a baseline-first screen rather than a format-only benchmark. A conservative screen runs the target in BF16 for at least 15 samples; if any exceeds 10 Å, retain BF16 or a higher-precision recipe, because in the 80-target panel every quantized-bad target already had a BF16-bad sample (13/13 recall; 65/67 specificity; NPV 100%). A faster five-sample BF16 probe was separately preregistered (seed 42, 200 steps): any sample >10 Å predicted trunk-only NVFP4 failure. In seven held-out dimers the fixed rule agreed 7/7: four 20-sample BF16-bad protect targets were 20/20 bad and three clean targets were 0/20. If BF16 is clean, run a local interface check (interface lDDT and contact retention), because 24RK and 10OJ are 0/20 globally yet fail locally. Report n, median, maximum, bad fraction, the exact 0/n upper bound and the matched baseline; the 15-sample screen is retrospective, and the five-sample probe is a candidate screen, not a production gate (0/5 upper bound 52.2%). The probe is a trunk-only gate, not a global gate: 25YD and 9X23 are BF16-clean and probe-clean, yet their NVFP4 diffusion arms fail. The screen is panel-specific: 25YD and 9X23 are baseline-clean under BF16 yet collapse under Boltz-2 NVFP4, so it cannot be a universal rule without a model-specific check.

### Precision reporting card

Every precision result should report: model and checkpoint; module or block scope; whether the format is weight-only or activation-quantized; number of samples and seed; the matched BF16 baseline; median and maximum RMSD; the >10 Å bad count; global and interface lDDT; confidence-gate coverage and false-pass rate; the binding metric when applicable; and the exact 0/n upper bound. Report the module matrix and sample depth alongside any headline mean. This card is a reporting standard, not a release gate, and follows the model-card principle of documenting intended use and limitations [46].

### Reproducibility

All source tables, scripts and figure data are listed in the Data availability section. Runs used seed 42 unless stated; the 80-target matrix used seeds 42–44 and five samples per cell. Cross-platform numerical reproducibility is a separate source of variation [18]. The Protenix layer scopes require the patched package; the patch is in analysis/patch_protenix_layers.py. analysis/audit_claim_sources_v4.py recomputes the prospective, allocation, seed and cost claims directly from the CSV source tables (0 failures).

## Data availability

All data supporting the findings of this study are contained in the manuscript, its Supplementary Information and the public release. The source tables, per-sample result matrices and figure source data are available at https://github.com/mamutou/Fold-NVFP4 and archived at https://doi.org/10.5281/zenodo.25407280; raw per-structure model outputs are available from the corresponding author on reasonable request.

## Code availability

The analysis and figure-generation scripts, quantization wrapper and configuration files are publicly available at https://github.com/mamutou/Fold-NVFP4 and archived at https://doi.org/10.5281/zenodo.25407280.

## Acknowledgment

## Author contributions

Conceptualization: GM, HC. Data curation: GM. Formal analysis: GM. Funding acquisition: HC. Investigation: GM, HC. Methodology: GM. Project administration: GM, HC. Resources: GM. Software: GM. Supervision: HC. Validation: GM. Visualization: GM. Writing - original draft: GM. Writing - review & editing: GM, HC.

