## Supplementary for "Median-safe is not sample-safe: target- and model-specific precision allocation for co-folding"

### Supplementary Information

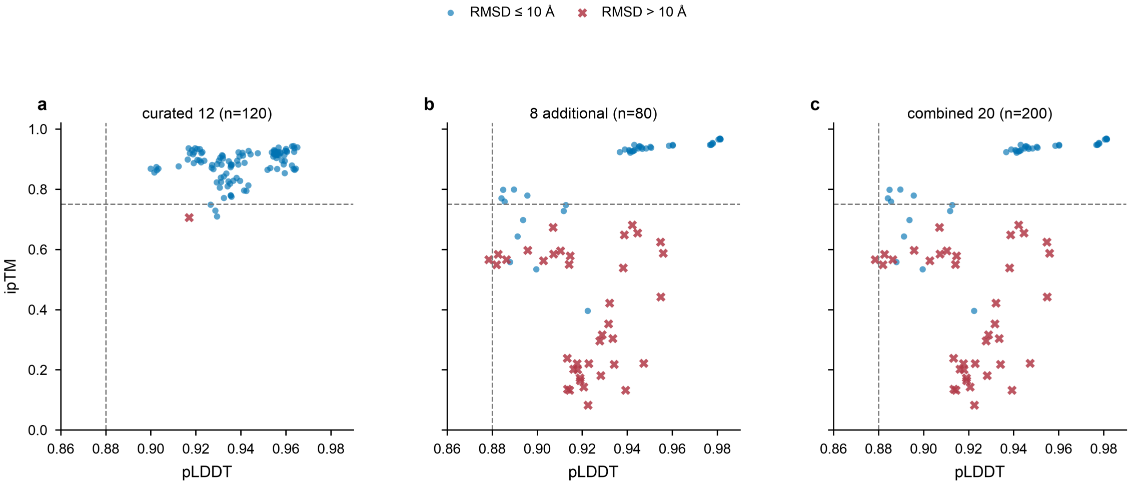



**Supplementary Fig. S1. pLDDT versus ipTM in the global-assembly stress test.**

Each point is one diffusion sample; red points have global RMSD >10 Å. Dashed lines mark pLDDT 0.88 and ipTM 0.75. The pLDDT-only gate admits high-confidence samples with wrong inter-chain orientation; the ipTM filter removes them at a coverage cost.

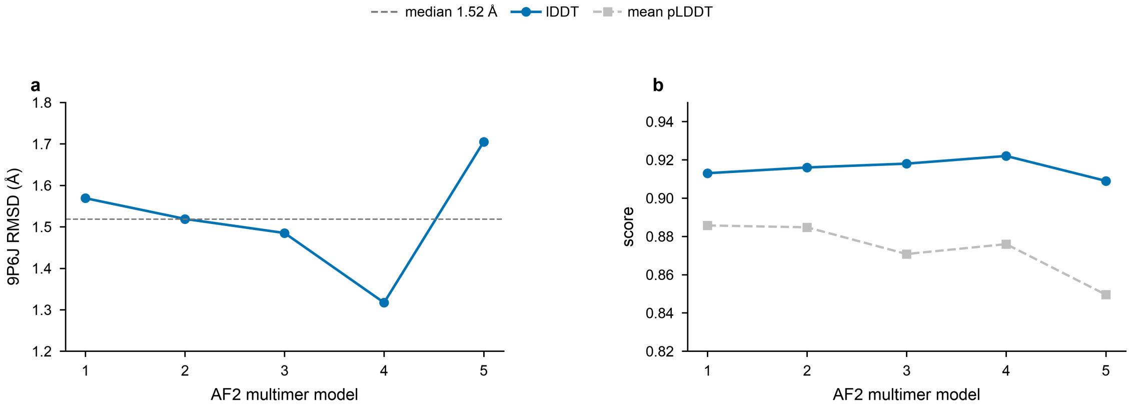



**Supplementary Fig. S2. AF2 multimer five-model spread on 9P6J.**

(a) Whole-complex RMSD for the five AF2 multimer v3 models; the dashed line is the median (1.52 Å). (b) lDDT and mean pLDDT for the same models. The median is used in the main text; the range is 1.32–1.71 Å.

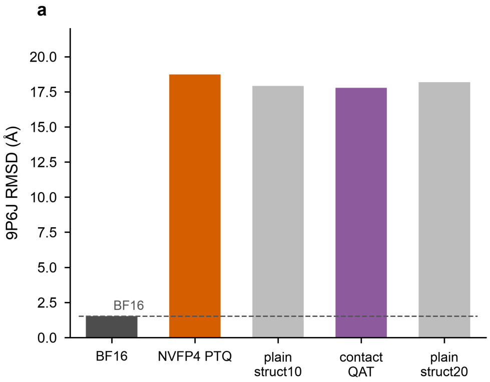


**Supplementary Fig. S3. QAT does not rescue the assembly.**

Structural QAT and contact-loss QAT remain at 17.8–18.2 Å on 9P6J, so the negative result is not an optimizer artefact.

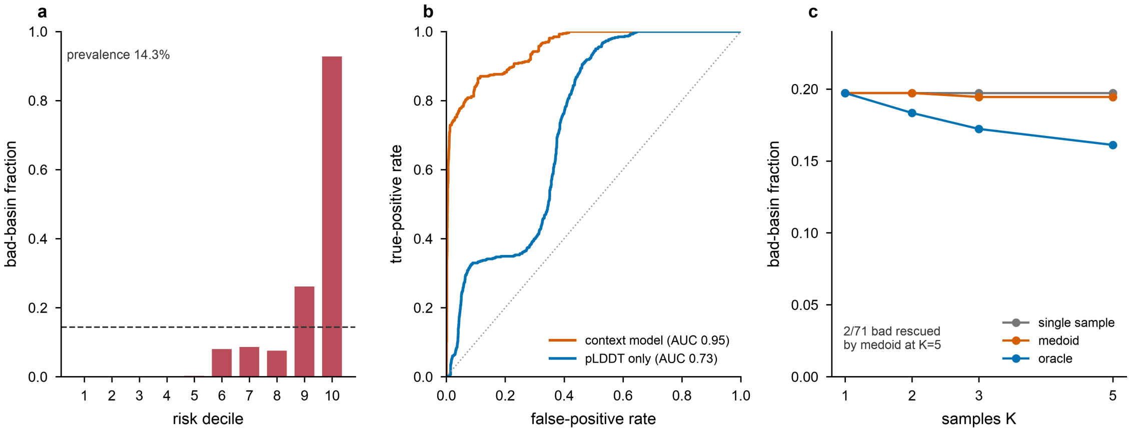


**Supplementary Fig. S4. Per-sample risk and cheap structural ensembles.**

(a) Bad-basin fraction by decile of the per-sample context risk score; dashed line is prevalence (14.3%). (b) Leave-one-target-out ROC for the context model and pLDDT alone on the 80-target panel. (c) Bad-basin fraction versus number of samples K for a single sample, a structural medoid, and the reference oracle on the 15-target ablation panel; the medoid rescues only 2/71 bad groups at K=5, while the oracle would rescue 13/71.

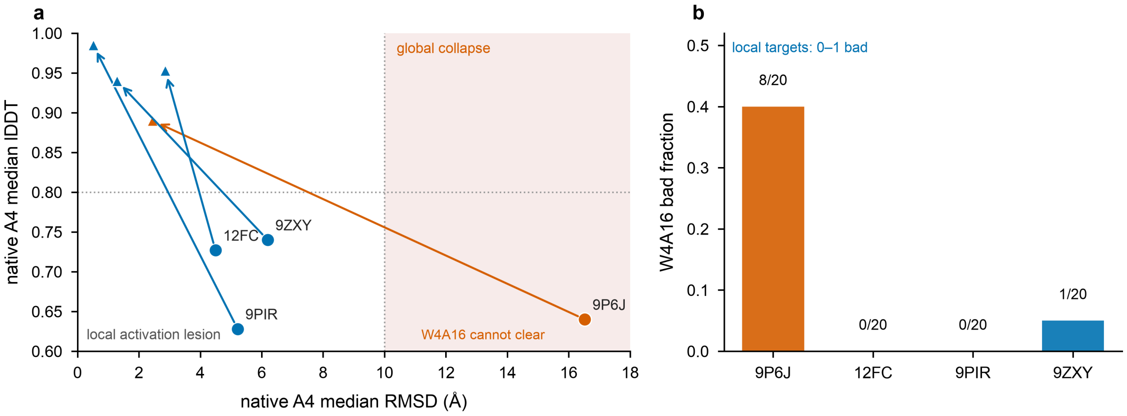


**Supplementary Fig. S5. Native A4 failure modes and W4A16 triage.**

(a) Native A4 median RMSD versus median lDDT for four targets; circles are A4, triangles are W4A16, and arrows connect the same target. The shaded region is global collapse (>10 Å). 9P6J is the only global bad basin; 12FC, 9PIR and 9ZXY are local activation lesions (RMSD <10 Å but lDDT 0.63–0.74). (b) W4A16 residual bad fraction: 9P6J 8/20 versus 0/20, 0/20 and 1/20 on the local targets. Five-sample A4 arms are exploratory; the 12FC, 9PIR and 9ZXY W4A16 arms have 20 samples (Fig. S7d). This is a triage hypothesis, not a validated release gate.

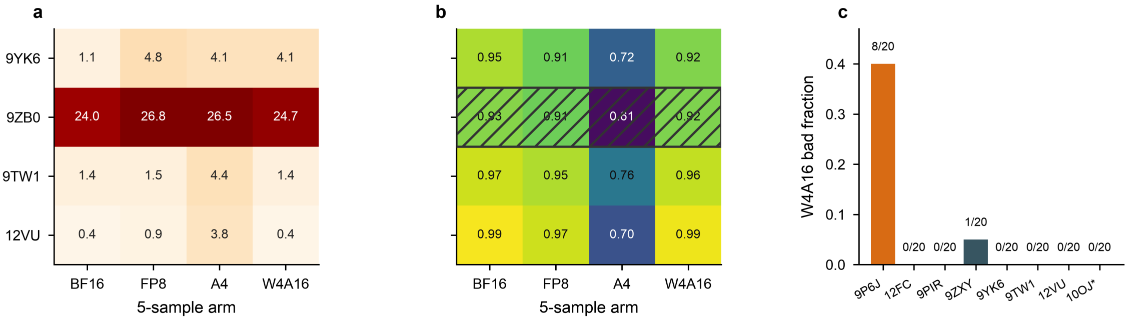


**Supplementary Fig. S6. Held-out native panel and W4A16 audits.**

(a) Median RMSD and (b) median lDDT for the four held-out targets across the five-sample arms. The 9ZB0 row is excluded (hatched in panel b): BF16 gave 24.0 Å global RMSD with ipTM 0.235, while each chain alone aligned at 1.7 Å, so this is a reference-assembly failure rather than a quantization effect. (c) W4A16 20-sample bad fraction for the earlier native audits and the three evaluable held-out targets. The 9P6J W4A16 arm is 8/20; 9ZXY is 1/20; 12FC, 9PIR, 9YK6, 9TW1 and 12VU are 0/20. The held-out panel therefore replicates the local-lesion mode but not a universal W4A16 residual-risk claim. The asterisk marks the post hoc 10OJ replacement (1.23 Å; 0/20 W4A16), which is not part of the frozen panel or H1–H3.

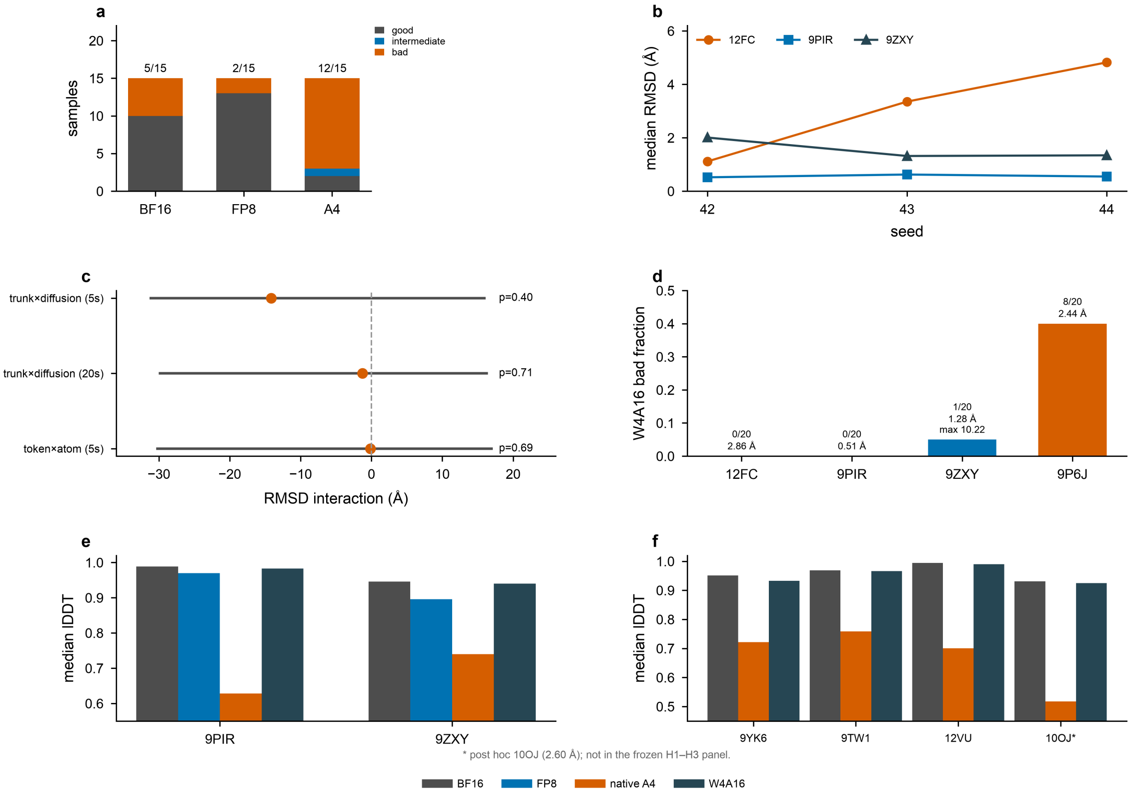


**Supplementary Fig. S7. Statistical and native controls.**

(a) 9P6J basin occupancy for 15 samples per precision mode: bad counts are 5/15 (BF16), 2/15 (FP8) and 12/15 (A4). This analysis is post hoc and single-target; the bad A4 samples do not form one tight alternative cluster (within-A4 median pairwise CA RMSD 17.4 Å versus 23.0 Å to BF16; permutation $p≈0.11$). (b) Seed sensitivity of the all-NVFP4 independent matrix: 12FC medians are 1.11/3.35/4.82 Å at seeds 42/43/44, 9PIR 0.52/0.62/0.55 Å and 9ZXY 2.01/1.32/1.34 Å; 0/45 samples exceed 10 Å, so the absence of universal collapse reproduces but the medians are not seed-stable. (c) Module interaction: the five-sample trunk×diffusion RMSD contrast is −14.15 Å ($p=0.40$), the 20-sample contrast −1.28 Å ($p=0.71$), the token×atom RMSD contrast is −0.16 Å ($p=0.69$), and the lDDT interaction $p=0.70$; we no longer claim a non-additive module interaction. (d) W4A16 20-sample audits: 12FC 0/20 (median 2.86 Å), 9PIR 0/20 (0.51 Å), 9ZXY 1/20

(1.28 Å; maximum 10.22 Å) and 9P6J 8/20 (2.44 Å); the exact 0/20 upper bound is 16.8%, so this is not zero risk. (e) Additional native targets: 9PIR BF16 0.46 Å/lDDT 0.989, FP8 0.75/0.970, A4 5.22/0.628, W4A16 0.51/0.983; 9ZXY 1.17/0.946, 4.34/0.896, 6.20/0.740, 1.29/0.940. Together with 12FC, these are local activation lesions (RMSD <10 Å, lDDT reduced by 0.21–0.36) that W4A16 restores; 9P6J is the distinct global bad-basin mode (A4 16.53 Å). The triage rule (moderate RMSD/low lDDT → W4A16 re-test; >10 Å collapse → not fixed) is a hypothesis, not a validated release gate. (f) Held-out targets and the post hoc 10OJ replacement; 10OJ* is 1.23 Å and is not part of the frozen H1–H3 panel.

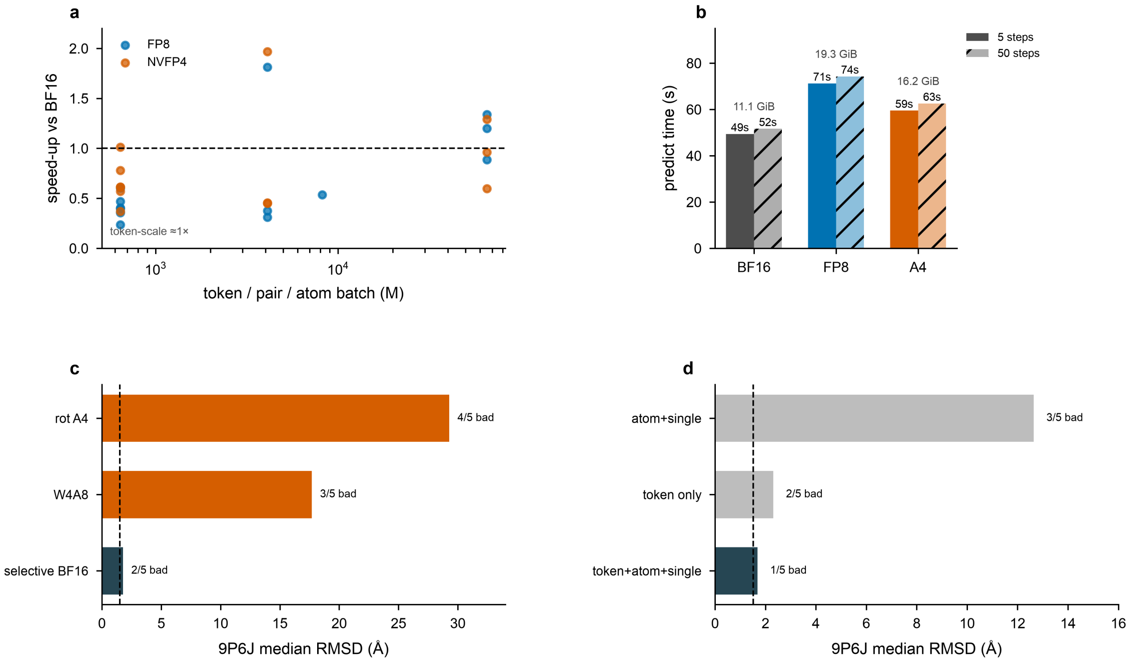


**Supplementary Fig. S8. Native cost, end-to-end and recipe controls.**

(a) Kernel-only speed-up versus BF16 for FP8 and NVFP4 across token, pair and atom shapes; token-scale GEMMs are near or below BF16 (0.24–1.01×), while large $4096^3$ and $8192^3$ GEMMs reach 1.81–2.94×. (b) 9P6J native end-to-end smoke tests at five and 50 diffusion steps: BF16 49/52 s, FP8 71/74 s and A4 59/63 s, with 11.1/19.3/16.2 GiB allocator memory; there is no wall-clock or peak-memory saving, and these are short-step smoke tests, not production benchmarks. (c) Native recipe variants: rotated A4 is 29.28 Å (4/5 bad), software W4A8 17.69 Å (3/5) and selective BF16 1.78 Å (2/5; 17.6 and 19.2 Å). Selective BF16 is an accuracy probe, not native FP4; the rotated result is a kernel/layout issue, not evidence against rotation. (d) W4A16 variants: token+atom+single is 1.69 Å (1/5 bad), token-only 2.32 Å (2/5) and atom+single 12.65 Å (3/5), so both token and atom/single need BF16 activations; this is a BF16-GEMM accuracy probe, not a speed recipe, and the 20-sample audit is 8/20 bad (Table S2).

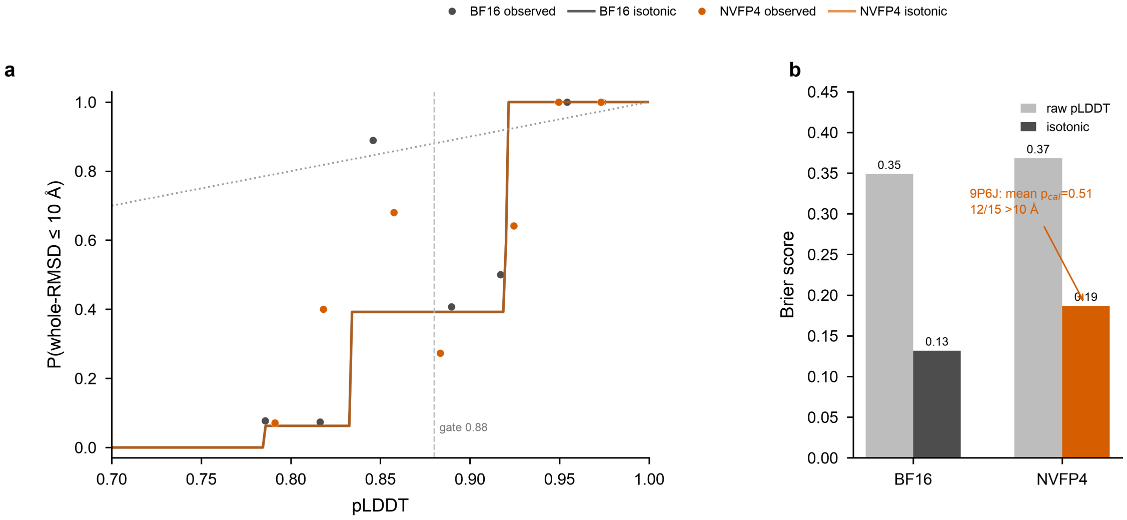


**Supplementary Fig. S9. Post-hoc isotonic calibration cannot recover an unseen assembly error.**

(a) Isotonic maps fitted on BF16 dimer samples, with observed success (whole-complex RMSD ≤10 Å) and the fitted curve for BF16 and NVFP4; the dashed line is the 0.88 pLDDT gate. (b) Brier score before and after isotonic calibration. Calibration lowers the Brier score but leaves 9P6J with a mean calibrated success probability of 0.51 while 12/15 samples exceed 10 Å; the calibration map therefore improves probability estimates without identifying a global register failure that local pLDDT did not encode.

**Supplementary Table S1. Three-axis module lesion on ten targets.**

Mean change relative to BF16 for the matched ten-target lesion panel; ΔlDDT and ΔpLDDT are in units of $10^{-3}$. Binding is the five-target × 20-compound affinity panel (mean Spearman ρ, BF16 → affinity-only NVFP4). Confidence-only is structurally exact but shifts pLDDT; affinity-only is exact for structure and confidence but changes the binding scale.

| module | ΔlDDT ($\times 10^{-3}$) | ΔpLDDT ($\times 10^{-3}$) | binding $\Delta\rho$ | verdict |
| --- | --- | --- | --- | --- |
| **trunk** | +1.80 | +3.58 | not measured | moves structure/confidence |
| **diffusion** | −1.46 | −0.16 | not measured | moves structure |
| **confidence** | 0.00 | −3.53 | not measured | coordinates exact; confidence shifts |
| **affinity** | 0.00 | 0.00 | +0.030 | structure/confidence exact; binding scale changes |

**Supplementary Table S2. Native precision card (200 steps, 20 samples).**

CA RMSD after Kabsch superposition; bad means whole-complex RMSD >10 Å. 9P6J is the only global bad-basin target in this native panel; 12FC, 9PIR and 9ZXY are local activation lesions under A4 and are restored by W4A16, with 9ZXY retaining 1/20 >10 Å. The zero count for 12FC/9PIR is 0/20, not zero risk (95% upper bound 16.8%). A one-sample 25YD cost probe (50 steps, --no_kernels) gave BF16 142 s/5.90 GiB, trunk-only 203 s/5.94 GiB and all-NVFP4 229 s/5.94 GiB; simulated dequantization gives no wall-clock or memory benefit, so the recipes are accuracy allocations, not throughput claims.

| target | arm | n | median RMSD (Å) | max (Å) | bad >10 Å | median lDDT | median pLDDT |
| --- | --- | --- | --- | --- | --- | --- | --- |
| **9P6J** | BF16 | 20 | 1.54 | 23.28 | 6/20 | 0.899 | 0.926 |
| **9P6J** | FP8 | 20 | 1.98 | 24.26 | 4/20 | 0.883 | 0.898 |
| **9P6J** | all-NVFP4 | 20 | 16.53 | 21.20 | 15/20 | 0.640 | 0.715 |
| **9P6J** | W4A16 | 20 | 2.44 | 20.31 | 8/20 | 0.890 | 0.903 |
| **12FC** | W4A16 | 20 | 2.86 | 6.15 | 0/20 | — | — |
| **9PIR** | W4A16 | 20 | 0.51 | 0.63 | 0/20 | — | — |
| **9ZXY** | W4A16 | 20 | 1.28 | 10.22 | 1/20 | — | — |

**Supplementary Table S3. Precision context and target-specific module logic.** 9P6J grid rows are 20 samples at seed 42; the 200-step audit is listed separately; five-sample median cells are visualised in Fig. 4a. 25YD and 9X23 are diffusion-driven: trunk-only safe, diffusion-only bad. 9P6J is the trunk-critical exception: trunk-only 17.58 Å/13 bad; all-NVFP4 16.53 Å/15 bad; diffusion-only 5.28 Å/2 bad. Trunk-only NVFP4 is 0/20 on 18 baseline-safe dimers (10 original panel dimers, 43CQ, 25YV/9VJK and five external dimers) and 13/20 on 9P6J. Five-sample BF16 probe: 9P6J 1/5 >10 Å; ten trunk-safe dimers 0/5. The preregistered prospective rule agreed 7/7; 20-sample BF16 baselines for the four protect targets were 20/20 bad. Stratified: 5 baseline-bad dimers 13–20/20 bad; 18 baseline-safe dimers 0/20 (0/18; 95% upper bound 15.3%). Five external baseline-safe dimers were 0/20. Mechanism controls. 9P6J all-NVFP4 contact retention falls from 0.90 to 0.00, whereas 25YV and 43CQ retain 0.53 and 0.68 despite global failure; in the external trunk-only arm, 9P6J retains 0.08 (IQR 0.00–0.91) versus 0.96–1.00 on the five baseline-safe dimers. Matched Gaussian noise in BF16 trunk reproduced 9P6J (13/20 bad; 18.08 Å) but left 25YV/43CQ/25YD at 0/20 (3.99/3.31/2.62 Å), so sensitivity is target-specific. Boltz-1 trunk-only was flat under both weight-only nvfp4 (9P6J 1.09 Å, 0/20) and protocol-matched nvfp4a4 (0.998 Å, 0/20), so this is a Boltz-2-specific mechanism. Protocol-matched NVFP4a4 drift does not separate outcomes (9P6J 0.249; 25YV/25YD/43CQ 0.201/0.206/0.265), and the probe remains a trunk-only gate: 25YV and 43CQ fail all-NVFP4 at 17/20 and 6/20.

| target | section | arm | seed | n | median (Å) | max (Å) | bad >10 Å |
| --- | --- | --- | --- | --- | --- | --- | --- |
| **9P6J** | trunk / diffusion grid | BF16 / BF16 | 42 | 20 | 1.54 | 23.28 | 6/20 |
| **9P6J** | trunk / diffusion grid | BF16 / FP8 | 42 | 20 | 1.58 | 22.88 | 6/20 |
| **9P6J** | trunk / diffusion grid | FP8 / BF16 | 42 | 20 | 1.52 | 19.70 | 4/20 |
| **9P6J** | trunk / diffusion grid | FP8 / FP8 | 42 | 20 | 1.55 | 19.00 | 2/20 |
| **9P6J** | trunk / diffusion grid | FP8 / NVFP4 | 42 | 20 | 2.53 | 20.01 | 6/20 |

| target | section | arm | seed | n | median (Å) | max (Å) | bad >10 Å |
|---|---|---|---|---|---|---|---|
| **9P6J** | trunk / diffusion grid | NVFP4 / FP8 | 42 | 20 | 17.33 | 23.62 | 12/20 |
| **9P6J** | trunk / diffusion grid | NVFP4 / BF16 | 42 | 20 | 8.09 | 23.36 | 10/20 |
| **9P6J** | trunk / diffusion grid | BF16 / NVFP4 | 42 | 20 | 10.23 | 20.07 | 10/20 |
| **9P6J** | trunk / diffusion grid | NVFP4 / NVFP4 | 42 | 20 | 15.51 | 22.50 | 11/20 |
| **9P6J** | 200-step module audit | NVFP4 trunk + BF16 diffusion | 42 | 20 | 17.584 | 22.702 | 13/20 |
| **9P6J** | 200-step module audit | BF16 trunk + NVFP4 diffusion | 42 | 20 | 5.281 | 16.059 | 2/20 |
| **9P6J** | 200-step module audit | all-NVFP4 | 42 | 20 | 16.526 | 21.199 | 15/20 |
| **25YD** | module localization | BF16 | 42 | 20 | 2.54 | 7.33 | 0/20 |
| **25YD** | module localization | NVFP4 trunk + BF16 diffusion | 42 | 20 | 3.11 | 5.56 | 0/20 |
| **25YD** | module localization | BF16 trunk + NVFP4 diffusion | 42 | 20 | 10.246 | 18.481 | 14/20 |
| **25YD** | module localization | all-NVFP4 | 42 | 20 | 10.47 | 11.50 | 18/20 |

| target | section | arm | seed | n | median (Å) | max (Å) | bad >10 Å |
| --- | --- | --- | --- | --- | --- | --- | --- |
| **9X23** | module localization | BF16 | 42 | 20 | 1.31 | 3.59 | 0/20 |
| **9X23** | module localization | NVFP4 trunk + BF16 diffusion | 42 | 20 | 1.38 | 3.44 | 0/20 |
| **9X23** | module localization | BF16 trunk + NVFP4 diffusion | 42 | 20 | 12.85 | 13.94 | 20/20 |
| **9X23** | module localization | all-NVFP4 | 42 | 20 | 12.50 | 13.39 | 20/20 |
| **12FC** | trunk-only 200-step | NVFP4 trunk + BF16 diffusion | 42 | 20 | 0.823 | 1.081 | 0/20 |
| **9PIR** | trunk-only 200-step | NVFP4 trunk + BF16 diffusion | 42 | 20 | 0.479 | 0.564 | 0/20 |
| **9WEP** | trunk-only 200-step | NVFP4 trunk + BF16 diffusion | 42 | 20 | 1.014 | 1.294 | 0/20 |
| **9ZXY** | trunk-only 200-step | NVFP4 trunk + BF16 diffusion | 42 | 20 | 1.173 | 1.413 | 0/20 |

| target | section | arm | seed | n | median (Å) | max (Å) | bad >10 Å |
| --- | --- | --- | --- | --- | --- | --- | --- |
| **24RK** | trunk-only 200-step | NVFP4 trunk + BF16 diffusion | 42 | 20 | 0.760 | 1.035 | 0/20 |
| **9X87** | trunk-only 200-step | NVFP4 trunk + BF16 diffusion | 42 | 20 | 1.176 | 1.328 | 0/20 |
| **28SQ** | trunk-only 200-step | NVFP4 trunk + BF16 diffusion | 42 | 20 | 1.069 | 1.163 | 0/20 |
| **25XZ** | trunk-only 200-step | NVFP4 trunk + BF16 diffusion | 42 | 20 | 5.782 | 6.261 | 0/20 |
| **35WL** | prospective protect | NVFP4 trunk + BF16 diffusion | 42 | 20 | 14.496 | 20.294 | 20/20 |
| **43CQ** | prospective allocate | NVFP4 trunk + BF16 diffusion | 42 | 20 | 3.149 | 3.456 | 0/20 |
| **26AO** | prospective protect | NVFP4 trunk + BF16 diffusion | 42 | 20 | 18.211 | 20.524 | 20/20 |

| target | section | arm | seed | n | median (Å) | max (Å) | bad >10 Å |
| --- | --- | --- | --- | --- | --- | --- | --- |
| **28DB** | prospective protect | NVFP4 trunk + BF16 diffusion | 42 | 20 | 14.571 | 21.772 | 20/20 |
| **9VY2** | prospective protect | NVFP4 trunk + BF16 diffusion | 42 | 20 | 23.345 | 29.462 | 20/20 |
| **25YV** | clean addendum allocate | NVFP4 trunk + BF16 diffusion | 42 | 20 | 3.744 | 4.602 | 0/20 |
| **9VJK** | clean addendum allocate | NVFP4 trunk + BF16 diffusion | 42 | 20 | 1.318 | 2.173 | 0/20 |
| **25YV** | all-NVFP4 scope | all NVFP4 | 42 | 20 | 10.388 | 12.232 | 17/20 |
| **43CQ** | all-NVFP4 scope | all NVFP4 | 42 | 20 | 9.744 | 10.637 | 6/20 |
| **12VU** | external baseline-safe | NVFP4 trunk + BF16 diffusion | 42 | 20 | 0.395 | 0.494 | 0/20 |
| **27HH** | external baseline-safe | NVFP4 trunk + BF16 diffusion | 42 | 20 | 1.897 | 2.008 | 0/20 |

| target | section | arm | seed | n | median (Å) | max (Å) | bad >10 Å |
| --- | --- | --- | --- | --- | --- | --- | --- |
| **28WR** | external baseline-safe | NVFP4 trunk + BF16 diffusion | 42 | 20 | 0.950 | 1.087 | 0/20 |
| **9SLT** | external baseline-safe | NVFP4 trunk + BF16 diffusion | 42 | 20 | 0.405 | 0.500 | 0/20 |
| **9UWB** | external baseline-safe | NVFP4 trunk + BF16 diffusion | 42 | 20 | 3.430 | 3.741 | 0/20 |
| **25YD** | seed/activation check | BF16 | 42 | 20 | 2.54 | 7.33 | 0/20 |
| **25YD** | seed/activation check | BF16 | 43 | 20 | 2.53 | 8.88 | 0/20 |
| **25YD** | seed 43 trunk-only replication | NVFP4 trunk + BF16 diffusion | 43 | 20 | 2.872 | 8.754 | 0/20 |
| **9X23** | seed 43 trunk-only replication | NVFP4 trunk + BF16 diffusion | 43 | 20 | 1.186 | 3.357 | 0/20 |
| **25YD** | seed/activation check | all-NVFP4 | 42 | 20 | 10.47 | 11.50 | 18/20 |
| **25YD** | seed/activation check | all-NVFP4 | 43 | 20 | 10.33 | 11.83 | 13/20 |

| target | section | arm | seed | n | median (Å) | max (Å) | bad >10 Å |
| --- | --- | --- | --- | --- | --- | --- | --- |
| **25YD** | seed/activation check | all-NVFP4 | 44 | 20 | 10.23 | 11.28 | 16/20 |
| **9P6J** | seed/activation check | activation-only a4w16 | 42 | 20 | 20.15 | 23.86 | 16/20 |
| **9P6J** | seed/activation check | activation-only a4w16 | 43 | 20 | 17.20 | 22.65 | 12/20 |
| **9P6J** | seed/activation check | activation-only a4w16 | 44 | 20 | 1.53 | 23.22 | 5/20 |

**Supplementary Table S4. External dimers, public PoseBench and FoldBench metric audit.**

External dimers are the reference-valid, screen-selected subset of 22 candidates (20 newly screened plus two anchors); the full screen retained eight reference-valid, ten reference-ambiguous and four aborted targets. The four independent dimers (24RK, 10OJ, 9WEP, 9X23) are a separate 20-sample panel: 24RK, 10OJ and 9WEP remain 0/20, 0/20 and 1/20 above 10 Å, but their NVFP4 medians move to 7.33, 8.04 and 9.27 Å and median lDDT falls to 0.453, 0.512 and 0.460; 9X23 reaches 12.50 Å with 20/20 bad. The pLDDT gate rejects every NVFP4 sample in this panel (0/80 coverage), so it is conservative but not a usable selector for these local failures. 25YD is a second strong collapse at seed 42; 12VU, 28WR, 9UWB, 9SLT and 27HH remain 0/20 bad but shift their NVFP4 medians to 3.9–6.2 Å. Public PoseBench complexes are four single-chain complexes with 20 samples per arm; 0/20 bad at both precisions, so the public single-chain benchmark misses the assembly failure. This is a pilot, not a benchmark reproduction. Independent FoldBench source data (FoldBench Supplementary Tables 3–4; 6,661 model–interface rows, 598 PDB entries, six models) contain 1,146 rows (17.2%) with DockQ $<0.23$ but lDDT $\geq 0.8$, 667 (10.0%) at lDDT $\geq 0.85$ and 95 (1.4%) at lDDT $\geq 0.90$; the reverse (DockQ $\geq 0.23$, lDDT $<0.6$) occurs in 167 rows. Local lDDT is therefore not a substitute for interface quality in a public benchmark, although FoldBench is not a precision experiment. The earlier five-sample

12FC W4A16 arm restores 1.10 Å; the 20-sample audit is 2.86 Å with 0/20 bad, and that zero count is not zero risk (95% upper bound 16.8%).

| cohort | target | n/arm | BF16 median (Å) | BF16 bad | NVFP4 median (Å) | NVFP4 bad | note |
|---|---|---|---|---|---|---|---|
| **external dimer** | 12VU | 20 | 0.36 | 0/20 | 3.87 | 0/20 | screen-selected |
| **external dimer** | 25YD | 20 | 2.54 | 0/20 | 10.47 | 18/20 | screen-selected |
| **external dimer** | 28WR | 20 | 0.94 | 0/20 | 5.55 | 0/20 | screen-selected |
| **external dimer** | 9UWB | 20 | 3.47 | 0/20 | 6.19 | 0/20 | screen-selected |
| **external dimer** | 9SLT | 20 | 0.36 | 0/20 | 4.17 | 0/20 | screen-selected |
| **external dimer** | 27HH | 20 | 1.85 | 0/20 | 6.24 | 0/20 | screen-selected |
| **independent 20** | 24RK | 20 | 0.77 | 0/20 | 7.33 | 0/20 | lDDT 0.973→0.453; local failure |
| **independent 20** | 10OJ | 20 | 1.26 | 0/20 | 8.04 | 0/20 | lDDT 0.937→0.512; local failure |
| **independent 20** | 9WEP | 20 | 1.06 | 0/20 | 9.27 | 1/20 | lDDT 0.968→0.460; local failure |
| **independent 20** | 9X23 | 20 | 1.31 | 0/20 | 12.50 | 20/20 | global and local failure |

| cohort | target | n/arm | BF16 median (Å) | BF16 bad | NVFP4 median (Å) | NVFP4 bad | note |
| --- | --- | --- | --- | --- | --- | --- | --- |
| **public PoseBench** | 5SAK_ZRY | 20 | 0.20 | 0/20 | 1.20 | 0/20 | pilot |
| **public PoseBench** | 5SB2_1K2 | 20 | 1.54 | 0/20 | 3.46 | 0/20 | pilot |
| **public PoseBench** | 5SD5_HWI | 20 | 0.69 | 0/20 | 1.34 | 0/20 | pilot |
| **public PoseBench** | 6YQW_82I | 20 | 0.23 | 0/20 | 0.76 | 0/20 | pilot |

**Supplementary Table S5. Cross-model controls on 9P6J, 25YD, 25YV and 9X23.** Protenix is flat (0/20 in every arm); Boltz-1 is trunk-only flat on 9P6J, while its diffusion/all-structural a4 arms are local lesions; OpenFold3 is not a clean negative control; DockQ confirms the module reversal. Full controls and caveats follow the table. Protenix has a full six-arm 20-sample audit and is flat (0/20 bad in every arm); confidence-only lowers pLDDT from 91.05 to 90.65 without moving coordinates. Three additional Protenix targets (10OK, 24KU, 9PIR) are also 0/20 in all 18 target–arm cells (table134). Boltz-1 on 9P6J at 20 samples is flat in its BF16/token/atom layer arms and trunk-only (0/20; median 1.23–1.30 Å; 1.09 Å weight-only; 0.998 Å nvfp4a4). A second-target 25YV trunk-only a4 run is also 0/20 (2.091 Å). DockQ on the same 9P6J samples separates the modules: trunk a4 0.89 (0.86–0.92), diffusion a4 0.43 (0.26–0.55) and all-structural a4 0.44 (0.30–0.55), so the module reversal is not an lDDT artefact. Its diffusion-only a4 and all-structural a4 arms are not globally collapsed but are locally degraded (4.692 and 4.607 Å; lDDT 0.680 and 0.683; 0/20 >10 Å), so the trunk-only flatness is module-specific, not a claim of global robustness. OpenFold3-preview 0.4.0 on 9P6J at 20 samples is not flat: BF16 has 4/20, token 5/20 and atom 3/20 samples above 10 Å (max 21.9–23.2 Å) despite medians of 1.56–1.67 Å; its first five samples were clean, so five-sample subsampling understates the tail.

Chain-permutation-aware rescoring leaves these bad counts unchanged (Table S5 source table150), so the tail is not a chain-label artifact. Exact two-sided 95% upper bounds for a zero-bad count are 52.2% (n=5), 30.8% (n=10) and 16.8% (n=20); a five-sample control cannot certify a <50% bad rate. Against BF16, the global bad-count delta is 0 for Boltz-1 and Protenix, −1 to +1 for OpenFold3 on 9P6J but +6 on 25YD token, and +9 for Boltz-2 9P6J (6/20→15/20 native A4); amplification is a model × target interaction, not a single-model property. On 9X23, Boltz-1 is 0/20 in every arm, whereas OpenFold3 is 18/20 bad under BF16 and remains 14–15/20 under NVFP4; that is a model-specific baseline failure, not a quantization phenotype. On 25YD and 9X23, trunk-only NVFP4 is 0/20, whereas diffusion-only is 14/20 and 20/20; the diffusion module carries the collapse. 9P6J is the trunk-critical exception: in the 200-step audit, trunk-only is 13/20 and all-NVFP4 15/20, but diffusion-only is 2/20, so this is precision allocation, not a universal recipe. Baseline dispersion is not a universal predictor: 9P6J has BF16 s.d. 8.7 Å and amplifies, whereas 9X23 has s.d. 0.54 Å and collapses 20/20; the interaction is model × target, not a simple bistability law. AF2 multimer is a five-model baseline with no quantized arm, and official AF3 is a BF16 baseline only. pLDDT is on the 0–100 scale for Protenix and not reported for the structural controls, so the two columns are not interchangeable. The table supports a model-dependent boundary, not an AF3-family law; OpenFold3 is not a clean negative control.

| model | arm | n | median RMSD (Å) | max / range (Å) | bad >10 Å | median lDDT | median pLDDT (0–100) |
|---|---|---|---|---|---|---|---|
| **Protenix** | BF16 | 20 | 0.812 | 0.850 | 0/20 | 0.942 | 91.1 |
| **Protenix** | trunk | 20 | 0.795 | 0.841 | 0/20 | 0.943 | 91.5 |
| **Protenix** | diffusion | 20 | 0.809 | 0.883 | 0/20 | 0.939 | 91.1 |
| **Protenix** | token | 20 | 0.801 | 0.846 | 0/20 | 0.942 | 91.0 |
| **Protenix** | atom | 20 | 0.821 | 0.878 | 0/20 | 0.941 | 91.1 |
| **Protenix** | confidence | 20 | 0.815 | 0.852 | 0/20 | 0.942 | 90.6 |

| model | arm | n | median RMSD (Å) | max / range (Å) | bad >10 Å | median lDDT | median pLDDT (0–100) |
|---|---|---|---|---|---|---|---|
| **Boltz-1** | bf16 | 20 | 1.234 | 1.576 | 0/20 | 0.936 | — |
| **Boltz-1** | token | 20 | 1.262 | 1.641 | 0/20 | 0.929 | — |
| **Boltz-1** | atom | 20 | 1.302 | 1.644 | 0/20 | 0.929 | — |
| **Boltz-1** | trunk nvfp4 | 20 | 1.089 | 1.303 | 0/20 | 0.936 | — |
| **Boltz-1** | trunk nvfp4a4 | 20 | 0.998 | 1.085 | 0/20 | 0.938 | — |
| **Boltz-1** | diffusion nvfp4a4 | 20 | 4.692 | 6.637 | 0/20 | 0.680 | — |
| **Boltz-1** | all structural a4 | 20 | 4.607 | 6.345 | 0/20 | 0.683 | — |
| **OpenFold3** | bf16 | 20 | 1.563 | 23.050 | 4/20 | 0.913 | — |
| **OpenFold3** | token | 20 | 1.587 | 23.166 | 5/20 | 0.912 | — |
| **OpenFold3** | atom | 20 | 1.670 | 21.931 | 3/20 | 0.902 | — |
| **Boltz-1 (25YD)** | bf16 | 20 | 5.026 | 8.696 | 0/20 | 0.834 | — |
| **Boltz-1 (25YD)** | token | 20 | 3.739 | 8.034 | 0/20 | 0.837 | — |
| **Boltz-1 (25YD)** | atom | 20 | 3.872 | 8.502 | 0/20 | 0.826 | — |
| **Boltz-1 (25YV)** | trunk nvfp4a4 | 20 | 2.091 | 2.419 | 0/20 | 0.912 | — |
| **OpenFold3 (25YD)** | bf16 | 20 | 8.557 | 11.345 | 1/20 | 0.831 | — |
| **OpenFold3 (25YD)** | token | 20 | 9.489 | 13.548 | 7/20 | 0.827 | — |

| model | arm | n | median RMSD (Å) | max / range (Å) | bad >10 Å | median lDDT | median pLDDT (0–100) |
| --- | --- | --- | --- | --- | --- | --- | --- |
| **OpenFold3 (25YD)** | atom | 20 | 8.955 | 12.239 | 2/20 | 0.829 | — |
| **Boltz-1 (9X23)** | bf16 | 20 | 1.962 | 2.783 | 0/20 | 0.958 | — |
| **Boltz-1 (9X23)** | token | 20 | 2.115 | 3.047 | 0/20 | 0.956 | — |
| **Boltz-1 (9X23)** | atom | 20 | 2.315 | 3.152 | 0/20 | 0.943 | — |
| **OpenFold3 (9X23)** | bf16 | 20 | 20.923 | 35.049 | 18/20 | 0.922 | — |
| **OpenFold3 (9X23)** | token | 20 | 20.895 | 36.362 | 15/20 | 0.922 | — |
| **OpenFold3 (9X23)** | atom | 20 | 18.892 | 35.067 | 14/20 | 0.922 | — |
| **Boltz-2 (25YD)** | bf16 | 20 | 2.545 | — | 0/20 | — | — |
| **Boltz-2 (25YD)** | trunk-only NVFP4 | 20 | 3.109 | 5.560 | 0/20 | 0.849 | — |
| **Boltz-2 (25YD)** | diffusion-only NVFP4 | 20 | 10.246 | 18.481 | 14/20 | 0.522 | — |
| **Boltz-2 (9X23)** | bf16 | 20 | 1.306 | 3.587 | 0/20 | 0.960 | — |
| **Boltz-2 (9X23)** | trunk-only NVFP4 | 20 | 1.382 | 3.441 | 0/20 | 0.958 | — |
| **Boltz-2 (9X23)** | diffusion-only NVFP4 | 20 | 12.853 | 13.937 | 20/20 | 0.501 | — |

| model | arm | n | median RMSD (Å) | max / range (Å) | bad >10 Å | median lDDT | median pLDDT (0–100) |
|---|---|---|---|---|---|---|---|
| **AF2 multimer v3** | BF16, 5 models | 5 | 1.519 | 1.317–1.705 | n/a | 0.916 | — |
| **Official AF3** | BF16 | 1 | 1.24 | — | n/a | — | — |

**Supplementary Table S6. Affinity panels.** The five-target panel uses 20 compounds per target at seed 42; the three-target panel repeats 20 compounds at seeds 42/43/44 (360 runs). Mean $\rho$ across the three targets is 0.577/0.586/0.603 for BF16 and 0.587/0.618/0.638 for NVFP4 at seeds 42/43/44; Q96SW2 is the weakest target but NVFP4 is numerically better there at all three seeds. P14416 is a weak control and O14842 a null-signal control; they are not evidence of five-target equivalence.

| panel | target | arm | n | Spearman $\rho$ | MAE (pIC50) |
|---|---|---|---|---|---|
| **5 × 20, seed 42** | P42866 | BF16 | 20 | 0.709 | 0.729 |
| **5 × 20, seed 42** | P42866 | affinity NVFP4 | 20 | 0.719 | 0.587 |
| **5 × 20, seed 42** | Q96SW2 | BF16 | 20 | 0.729 | 0.763 |
| **5 × 20, seed 42** | Q96SW2 | affinity NVFP4 | 20 | 0.782 | 0.708 |
| **5 × 20, seed 42** | P53779 | BF16 | 20 | 0.722 | 0.972 |
| **5 × 20, seed 42** | P53779 | affinity NVFP4 | 20 | 0.788 | 0.857 |
| **5 × 20, seed 42** | P14416 | BF16 | 20 | 0.262 | 0.794 |
| **5 × 20, seed 42** | P14416 | affinity NVFP4 | 20 | 0.380 | 0.788 |
| **5 × 20, seed 42** | O14842 | BF16 | 20 | 0.214 | 1.116 |
| **5 × 20, seed 42** | O14842 | affinity NVFP4 | 20 | 0.114 | 1.176 |
| **3 × 20 × 3 seeds** | P42866 | BF16 | 60 | 0.733 (mean; 0.693–0.785) | 0.424 |
| **3 × 20 × 3 seeds** | P42866 | affinity NVFP4 | 60 | 0.727 (mean; 0.690–0.791) | 0.537 |

| panel | target | arm | n | Spearman $\rho$ | MAE (pIC50) |
| --- | --- | --- | --- | --- | --- |
| **3 × 20 × 3 seeds** | P53779 | BF16 | 60 | 0.648 (mean; 0.609–0.675) | 0.745 |
| **3 × 20 × 3 seeds** | P53779 | affinity NVFP4 | 60 | 0.644 (mean; 0.605–0.668) | 0.695 |
| **3 × 20 × 3 seeds** | Q96SW2 | BF16 | 60 | 0.384 (mean; 0.362–0.403) | 0.778 |
| **3 × 20 × 3 seeds** | Q96SW2 | affinity NVFP4 | 60 | 0.472 (mean; 0.457–0.496) | 0.692 |

**Supplementary Table S7. Deployment and risk-control boundary.** Target-level split conformal uses 40 calibration targets (seeds 42–43) and 40 held-out targets (seed 44); coverage and false-pass are on the held-out set. The sample-level rows use the 3,600-sample target-disjoint five-fold OOF table; the nominal budget is not met under sample/target clustering, so this is an empirical boundary, not a conformal guarantee. The fixed pLDDT 0.88 row is the operating point used in the main text.

| endpoint | setting | n | coverage | bad pass | false-pass / bad rate |
| --- | --- | --- | --- | --- | --- |
| **target-level conformal** | 5% budget | 40 | 0.550 | 0/22 | 0.000 |
| **target-level conformal** | 10% budget | 40 | 0.850 | 4/34 | 0.118 |
| **target-level conformal** | 15% budget | 40 | 1.000 | 5/40 | 0.125 |
| **fixed pLDDT 0.88** | pLDDT gate | 40 | 0.725 | 3/29 | 0.103 |
| **sample-level context** | 5% nominal | 3600 | 0.883 | 195 | 0.061 |

| endpoint | setting | n | coverage | bad pass | false-pass / bad rate |
| --- | --- | --- | --- | --- | --- |
| **sample-level context** | 10% nominal | 3600 | 0.966 | 401 | 0.115 |
| **sample-level context** | 20% nominal | 3600 | 0.996 | 501 | 0.140 |
| **sample-level pLDDT** | 5% nominal | 3600 | 0.531 | 153 | 0.080 |
| **sample-level pLDDT** | 10% nominal | 3600 | 0.746 | 379 | 0.141 |
| **sample-level pLDDT** | 20% nominal | 3600 | 0.980 | 496 | 0.141 |
